# Landscape genomics applied to local breeds: disentangling population structure and environmental effects in the search for adaptive loci

**DOI:** 10.64898/2026.12.13.772809

**Authors:** Carl Kroger, Romuald Rouger, Michel Sourdioux, Michèle Tixier-Boichard, Loukou N’Goran Etienne, Yapi-Gnaoré Chia Valentine, Andreia Amaral, Tatiana Zerjal, Gwendal Restoux

**Author notes:** Corresponding author: Gwendal Restoux, Corresponding author’s.

## Abstract

Landscape genomics aims to identify genomic loci associated with environmental conditions. However, its application to local breeds remains challenging because their strong population structure and restricted geographical distributions can impact genotype-environment associations, complicating the identification of candidate adaptive loci.

In this study, we address these methodological challenges using a dataset of 455 individuals from 25 local chicken breeds genotyped for 45,212 SNPs. Comparison with three representations of population structure, based on PCA, ancestry coefficients and latent factors, revealed that latent factors captured similar patterns of population structure, while exhibiting weaker correlations with climatic variables. Using population-based permutation to assess model significance and variance partitioning to disentangle the contributions of population structure and climate to genomic variation, we identified an appropriate level of population structure to account for in landscape genomic models. We further implemented a workflow in which the same representation of population structure was used across three landscape genomic approaches: latent factor mixed models (LFMM), partial redundancy analysis (pRDA) and gradient forest (GF), allowing for appropriate comparisons among methods.

Using the proposed framework, we identified 66 candidate genes supported by at least two of the three landscape genomic approaches, including several genes involved in energy metabolism, calcium signaling and neurotransmitter release, highlighting biological processes potentially relevant to climatic adaptation. Overall, the proposed workflow provides a methodological framework for improving the robustness of genotype-environmental associations in genetically differentiated populations with restricted geographical distribution, facilitating the investigation of the genetic basis of climatic adaptation in local breeds.

## BACKGROUND

Local breeds represent an often underexplored component of domestic animal genetic diversity, with distinct phenotypic and genetic characteristics that reflect the combined effects of genetic drift, isolation, cross-breeding, human-driven selection and environmental pressures [1–3]. Despite their historical and genetic significance, approximately 70% of local breeds worldwide are at risk of extinction [4, 5]. For local chicken breeds, the threat of extinction is largely driven by the expansion of commercial crossbreds, as the higher productivity of the specialized broiler and layer lines has led many farmers to abandon their less productive counterparts [6].

Modern chicken production largely relies on crossbred progeny obtained from a small set of commercial breeding lines consisting of brown egg layers, white egg layers and broilers. These highly productive lines are the result of more than seventy years of intense genetic selection, which has dramatically increased productivity and efficiency [7, 8] but has reduced their robustness [9] making them more sensitive to both biotic and abiotic stressors[11–13]. Although these commercial lines dominate the global chicken market, they represent only a fraction of the genetic diversity that exists within *Gallus gallus domesticus* [11, 12], which encompassing more than 1600 breeds worldwide [4].

The productivity of local breeds is generally lower than that of cosmopolitan breeds, however, they are widely regarded as more robust and better adapted to diverse environments [3, 12–15]. Thus, local breeds represent a valuable resource for identifying genomic elements involved in climate adaptation [16]. In addition, their suitability for alternative production systems, such as extensive, free-range or low-input farming, may contribute to more sustainable poultry production [2, 17].

The genetic makeup of modern European local chicken breeds reflects contribution from both Asiatic and European ancestry [11, 12, 18]. Beyond this ancestry, their genomes preserve traces of their demographic and breeding histories, as well as potential ancestral signatures of adaptation to local environmental conditions [1, 19]. This latter point makes local chicken breeds an interesting model to identify genomic regions or populations prone to cope with climate change.

Selection-scan methods are traditionally used to detect signatures of selection, including within or cross-population approaches [14, 20–22]. These methods mainly rely on the detection of drops in genetic diversity across the genome or genetic differentiation between groups of individuals (e.g. breeds) [23]. However, because these methods do not explicitly incorporate environmental variables, they cannot directly link identified selection signatures to environmental drivers, such as climate. Interpretations of such results, can also be limited by incomplete phenotypic, environmental and historical characterization of the breeds under comparison, a common challenge for local breeds [19, 24]. Consequently, signals identified by selection-scan methods may reflect selection driven by breeding practices or community preferences rather than climatic adaptation.

The field of genomic-environment association studies (GEA), and in particular landscape genomics, offers an appropriate framework for addressing these limitations. The main rational of landscape genomics is to correlate genetic variation with environmental variables in order to identify loci potentially involved in local adaptation [25–28]. Landscape genomics encompasses multiple methods including multivariate analyses, like redundancy analyses (RDA) [29], linear models, like latent factor mixed models (LFMM) [30], or machine learning approaches, such as Gradient Forest (GF) [31]. Given the diversity of the statistical approaches used in GEA studies, a multi-method approach is often recommended to capture different patterns of adaptation and increase confidence in the identified candidate loci [28, 32, 33].

Landscape genomic techniques have been increasingly applied to local breeds particularly in goats, sheep and cattle [34–40]. However, its application remains challenging due to the strong genetic structure often observed in local breeds [1, 19], which can lead to spurious associations between allele frequencies and environmental variables.

Several approaches accounting for population structure within GEA models have been developed [41]. One strategy consists of including population strucure as a conditioning variable in the model, as in partial redundancy analysis (pRDA). In this approach, the effect of population structure, represented for instance by ancestry coefficients estimated by admixture analyses [42], is accounted for before testing the effect of the environment [29]. Another strategy consists of using latent factors to estimate genetic structure while simultaneously estimating genotype-environment associations to avoid confounding effects, as implemented in LFMM [43].

The geographic distribution of local breeds also poses a challenge for landscape genomics studies. Local breeds are often geographically restricted and maintained in relatively small populations concentrated in a limited number of farms (i.e local) [19]. When applied to landscape genomics, this spatially clustered sampling pattern can further exacerbate confounding between population structure and climatic variation, while also raising concerns about pseudoreplication. In particular, when a single breed is associated with a single environment, breed structure may capture much of the environmental variation, making it difficult to disentangle genetic population structure from environmental effects [26]. Consequently, considering intermediate levels of genetic structure should theoretically make it possible to have enough environmental variability within genetic clusters to identify genetic-environment correlations. To our knowledge, no studies have yet provided guidance on how to define appropriate genetic clusters for GEA analyses in such locally adapted populations.

Although landscape genomic approaches offer promising opportunities to investigate environmental adaptation in local breeds, several methodological challenges remain. In this study, using chicken as a model, we investigated the relationship between population genetic structure and environmental variation in local breeds and evaluated how different representation and levels of genetic structure influence GEA analyses. We also proposed a framework for assessing model significance and determining the appropriate level of population structure to account for in landscape genomic analyses. Finally, we investigated how population structure can be incorporated across three complementary methods (LFMM, pRDA and GF) to identify candidate loci potentially involved in local adaptation.

## METHODS

### Sampling

This study was based on genotyping data derived from DNA samples collected from local chicken breeds within the framework of previous research projects. Breeds were selected based on the following criteria: free-range rearing in the region of their initial development, weak selection pressure for production traits and well-defined phenotypic standards. A total of 455 individuals representing 25 breeds spanning six countries (France, Russia, Iceland, Israel, Norway and Côte d’Ivoire) were included in the study. The DNA samples for French breeds originated from the BioDivA collection [12] currently managed by the @BRIDGe biobank [44]. DNA samples for breeds originating from Russia, Iceland, Israel and Norway originated from the Aviandiv DNA bank hosted at INRAE under the AvianDiv European project [45]. Samples from Côte d’Ivoire were part of the DURAS project [46]. No animal sampling or animal experimentation was performed for the present study.

As the partial redundancy analysis (pRDA) relies on multivariate linear regressions between genetic and environmental variables, uneven sampling among populations can bias the model [29]. Therefore we balanced the number of individuals per breed using the *rel-cutoff* command in plink1.9 [47] with a threshold of 0.125, allowing to keep only the most unrelated individuals for the analysis. For breeds with more than 20 individuals after filtering, a random subset of 20 individuals was selected. Breed name, breed code, sample size, country of origin and central coordinate are presented in **Table 1**.

**Table 1:** Description of breed name, breed code, sample size, country of origin and central coordinates.

| **Breed Name** | **Breed Code** | **Sample Size** | **Country** | **Central Coordinate** |  |
|  |  |  |  | **Latitude** | **Longitude** |
|---|---|---|---|---|---|
| Poule d’Alsace | ALS | 20 | France | 48.57 | 7.75 |
| Barbezieux | BAR | 20 | France | 45.47 | -0.15 |
| Bourbonnaise | BOU | 20 | France | 46.57 | 3.34 |
| Coucou de Rennes | CDR | 20 | France | 48.11 | -1.68 |
| Charollaise | CHA | 20 | France | 46.44 | 4.28 |
| Cou nu du Forez | CNF | 20 | France | 45.74 | 4.23 |
| Contres | CON | 15 | France | 47.42 | 1.43 |
| Gasconne | GAS | 20 | France | 43.43 | 0.58 |
| Gâtinaise | GAT | 20 | France | 48.15 | 2.70 |
| Gauloise Grise | GLG | 20 | France | 46.21 | 5.23 |
| Gauloise Noire | GLN | 20 | France | 46.63 | 5.22 |
| Geline de Touraine | GDT | 20 | France | 47.13 | 1.00 |
| Gournay | GOU | 20 | France | 49.48 | 1.72 |
| Grise du Vercors | GDV | 20 | France | 45.02 | 5.29 |
| Hergnies | HER | 10 | France | 50.48 | 3.52 |
| Houdan | HOU | 20 | France | 48.79 | 1.60 |
| Le Mans | MAN | 6 | France | 48.01 | 0.20 |
| Marans | MAR | 18 | France | 46.30 | -1.00 |
| Merlerault | MER | 19 | France | 48.70 | 0.29 |
| Noire du Berry | NDB | 20 | France | 46.95 | 1.99 |
| Jaerhoens | NOR | 20 | Norway | 58.74 | 5.6477 |
| Icelandic Landrace | ICE | 20 | Iceland | 65.00 | -19.00 |
| Orlov | ORV | 13 | Russia | 55.00 | 35.00 |
| Bedouin | BED | 14 | Isreal | 31.78 | 35.20 |
| Côte d’Ivoire | IVC | 20 | Côte d’Ivoire | 7.711 | -5.49 |

### Genomic data

All individuals within this study were genotyped with the 60K Illumina Beadchip [48], and SNP positions were updated to the genome assembly bGalGal1.mat.broiler.GRCg7b [49]. Quality control was performed using the Plink 1.9 software with a minor allele frequency threshold of 0.001 (-maf function), an individual call rate of 99% (-mind function), and a SNP call rate of 95% (-geno function). After removing the SNP located on sexual chromosomes, this resulted in 45,212 autosomal SNPs for 455 individuals with a total call rate of 99.8% before imputation. Missing genotypes in both pruned and unpruned dataset were imputed using the impute() function from the LEA package (v3.20.0) [50], with K = 25 corresponding to the number of breeds in the dataset.

A linkage disequilibrium (LD) pruned dataset was used for all population structure analyses. Linked markers were removed after imputation with the *–indep-pairwise* function from Plink 1.9 software using a sliding window of 30 SNPs, a step size of 10 SNPs, and an *r*² threshold of 0.8. This resulted in a pruned dataset of 43,593 autosomal SNPs.

### Climate data

Nineteen climate variables representing fluctuations in temperature and precipitation across the year, as well as elevation, were collected from WorldClim Version 2.1 database [51, 52]. Global climate data trends from 1970-2000 was downloaded as raster files at a resolution of 30 arc-seconds (∼1km^2^) (**Table 2**). Indeed, the goal was to get an overall picture of the climate experienced by breeds over time to detect long-term adaptation of local breeds and thus environmental conditions should not be influenced by a single outlier or recent time point.

**Table 2.**
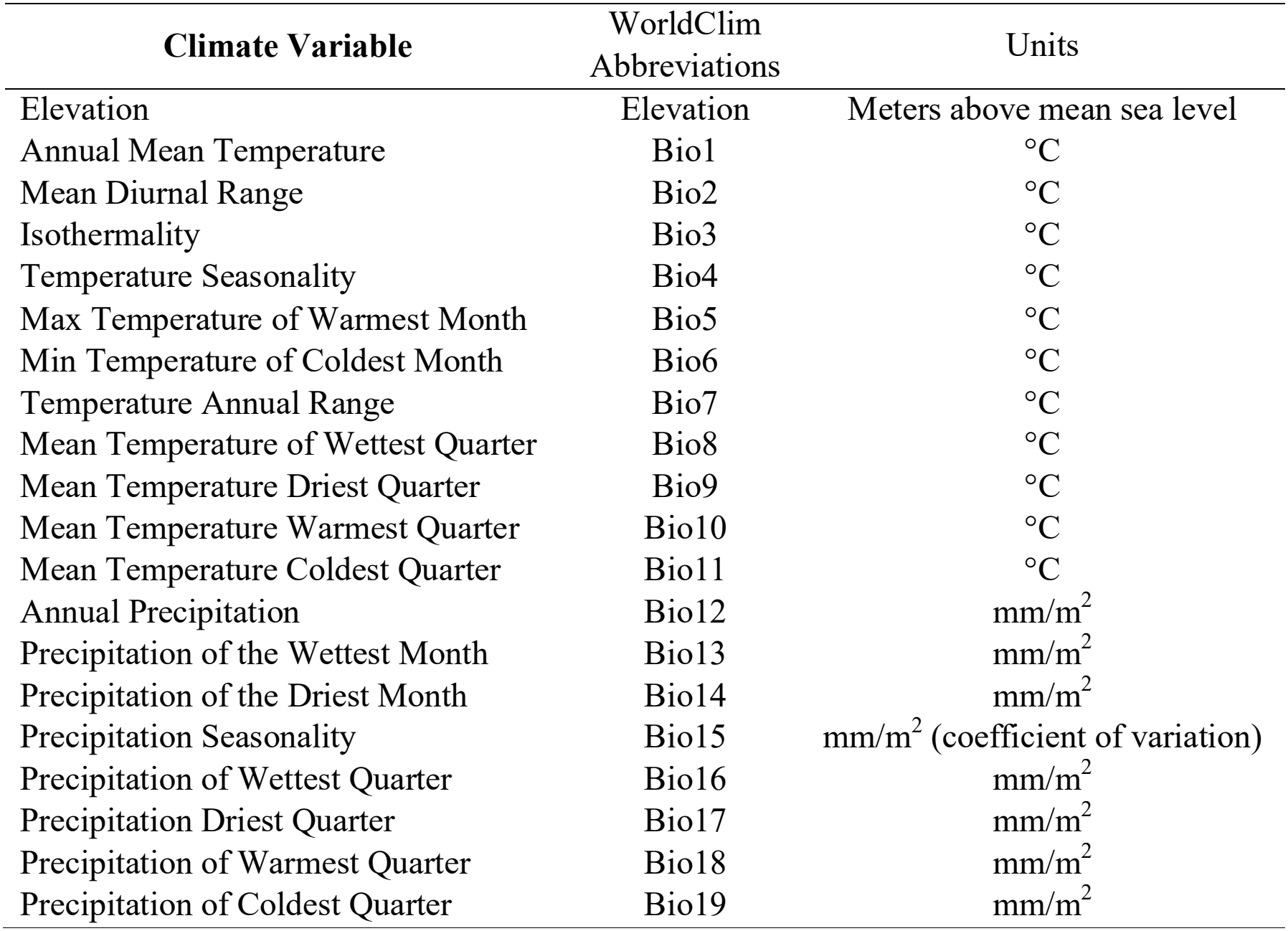
WorldClim version 2.1 climate data for 1970-2000 resolution of 30 arc seconds.

For most of the breeds, samples were collected from a single farm or from a small number of closely located farms. As a result, multiple individuals within a breed shared the same coordinate and, therefore, identical climate information. To better represent the historical distribution of each breed and capture the environmental variability within its presumed ancestral region of origin, 25 unique coordinates were randomly sampled within a 625km^2^ square (25kmx25km) area centered on each breed’s central coordinate (Table 1). Fig. 1 shows the distribution of breeds and their 25 unique coordinates across annual mean temperature (Bio 1, Table 2). Climate information was extracted for each of these unique coordinates, and a principal component analysis (PCA) was performed on the resulting data frame using the FactoMineR package [51]. The first four PCA axes of these climatic variables (cPCA hereafter) were then extracted to create the regional climatic dataset (RCD) made of 25 pseudo-observations of 4 independent climatic variables (i.e. 4 cPCA coordinates) for each geographical region (i.e. geographic origin of breed) under scrutiny. Then, each genotyped individual was assigned a unique set of climatic variables extracted from the RCD of their region of origin.

**Fig. 1.**
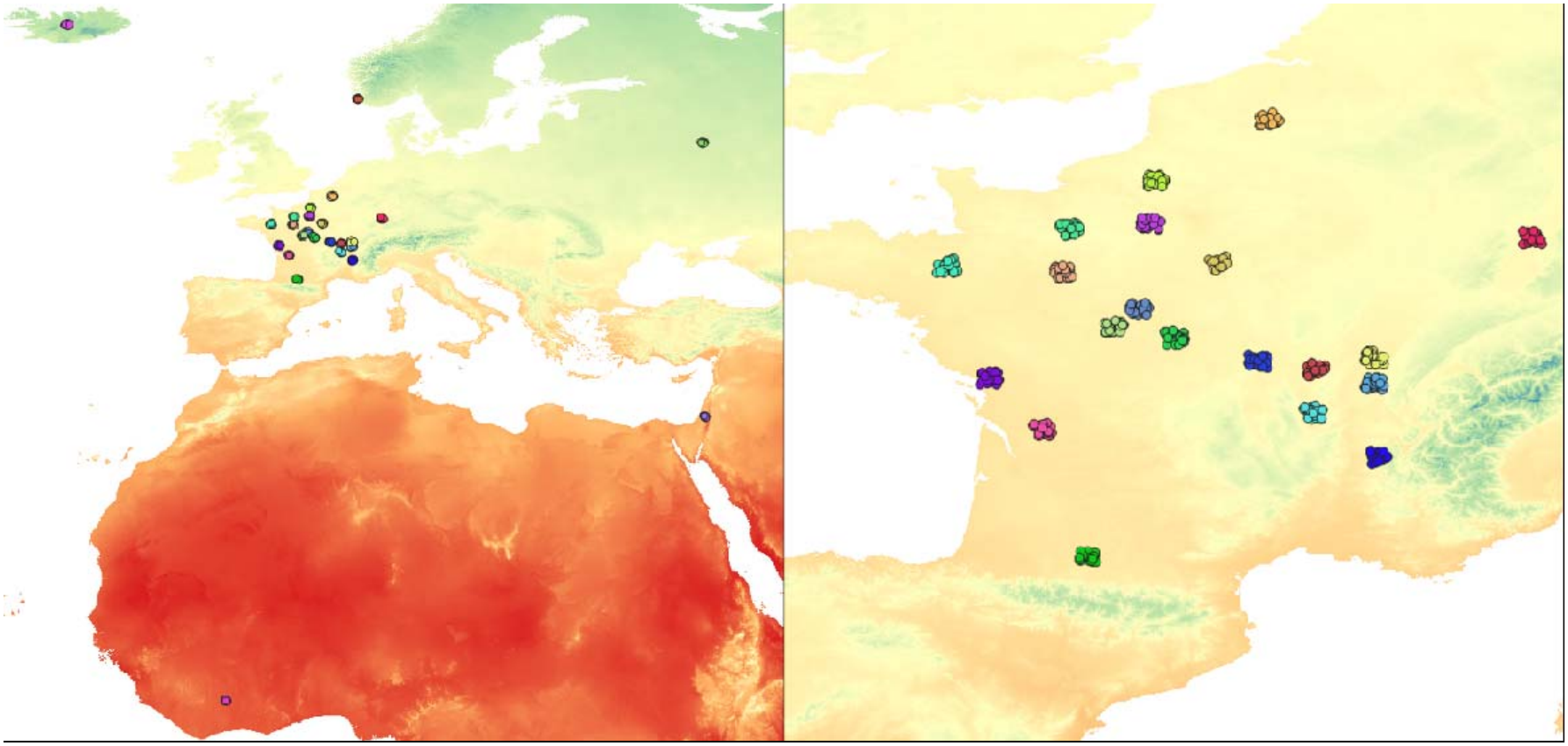
Geographic distribution of chicken breeds across the mean annual temperature gradient (Bio1). The left panel shows the geographic distribution of chicken breeds across the Bio1 gradient. The right panel illustrates the 25 unique climate coordinates generated for each breed, using French chicken breeds as an example.

### Population structure analysis

Population structure was investigated using the LD-pruned genotype dataset. Pairwise *F*_ST_ values between breeds were calculated using the *gl.fst.pop()* function of the dartR package v2.9.9.5 [53, 54] according to the Wright method and updated by Weir and Cockerham [55, 56]. The resulting pairwise *F*_ST_ matrix was then used to construct a neighbor-joining tree using the APE package [57]. Isolation by distance (IBD) was assessed using a Mantel test comparing genetic distances, calculated as *F*_ST_ */* (1- *F*_ST_), with the log of pairwise geographical distances (latitude and longitude) [58], using the mantel.rtest() function from the ADE4 R package [59]. Genomic principal component analysis (gPCA hereafter) was performed on genome-wide SNP data using the -pca command in PLINK v1.9 [47].

Genomic ancestry proportions were estimated using the snmf() function from the LEA package [50], considering ancestral clusters ranging from K = 2-30, with 10 repetitions per K. The number of K investigated in sNMF exceeded the number of populations under scrutiny (i.e. 25) in order to get a clearer visualization of the cross-validation curve to select the appropriate number of clusters.

Latent factors accounting for population structure were also estimated from the LD-pruned dataset and the cPCA using the *lfmm2()* function from the LEA package [30, 50], considering K values ranging from 2 to 25. The latent factors estimated jointly and independently from the environment effect are thus more prone to limit confounding effects with climate [43].

RV coefficients were computed using the rv.test() function from the ade4 R package [59] to quantify the degree of similarity between pairs of multivariate data matrices by comparing their patterns of variation [60, 61]. We first assessed the relationships between climatic variation and three measures of population structure: gPCA coordinates, ancestry proportions obtained from ‘snmf’, and latent factors derived from LFMM considering K values ranging from 2 to 25. Then, we assessed whether latent factors captured similar patterns of population structure to those represented by the gPCA coordinates and sNMF ancestry proportions.

### Choosing the level of population structure

#### Model significance

A breed-based permutation procedure was implemented to assess the significance of the adjusted R^2^ obtained from pRDA model A shown in Table 3. All pRDA models were implemented using the *rda()* function from the vegan package [62]. For each permutation, geographic centers were randomly assigned among breeds, and each individual within a breed was assigned to a unique climate profile from the RCD associated with the newly assigned geographic center. A null distribution of adjusted R^2^ values were generated using999 permutations for each level of population structure (K = 2 – 25). The observed adjusted R^2^ was then compared with the corresponding null distribution to calculate an empirical *p*-value.

**Table 3.** Summary of models used for variance partitioning in partial redundancy analysis (pRDA).

| **Abbreviation** | Model |
|---|---|
| Model A | Genotype ~ cPCA \| Population Structure |
| Model B | Genotype ~ Population Structure \| cPCA |
| Model C | Genotype ~ cPCA |
| Model D | Genotype ~ Population Structure |
| Model E | Genotype ~ cPCA + Population Structure |
| *Confounding = R<sup>2</sup><sub>Adj, Model E</sub> – R<sup>2</sup> <sub>Adj, Model A</sub> – R<sup>2</sup> <sub>Adj, Model B</sub>* |  |

### Variance partitioning

Variance partitioning was performed using pRDA to decompose genetic variation into fractions explained by population structure (represented by latent factors), by cPCAs, and by their shared contributions [29]. All corresponding models are presented in Table 3. Analyses were conducted across the first 25 latent factors, with an additional latent factor incorporated in each successive analysis (K = 2-25).

Model A quantifies the variance only explained by the cPCAs after conditioning on population structure, whereas model B estimates the variance only explained by population structure after conditioning on the cPCAs. Models C and D estimate the variation explained by each set of variables (i.e. population structure or climate) without conditioning on the other one. Model E estimates the total amount of variation jointly explained by both cPCAs and population structure. The fraction of shared variation that cannot be uniquely attributed to either cPCAs or genetic structure (i.e. confounding hereafter), was calculated by subtracting the adjusted R² values of model A and model B from the adjusted R² value of the full model (model E) [29].

### Influence of the level of population structure on candidate SNP detection

To assess the influence of population structure correction on the detection of candidate SNPs, pRDA and LFMM analyses were performed using the same response (unpruned genotypes) and explanatory (cPCA) matrices. For both approaches, the number of latent factors used to account for population structure was progressively increased from K = 12 to K = 25, in increments of one.

For pRDA, model A was fitted using the *rda()* function from the *vegan* R package [62]. SNPs were considered candidates if their loading scores on at least one canonical axis deviated from the mean loading score by more than three standard deviations (±3 SD).

The LFMM method was performed using the *lfmm2()* function to calculate latent factors and *lfmm2.test()* function (full = TRUE, genomic.control = TRUE) to test associations between individual SNPs and cPCA corrdinates, both implemented in the LEA package [50]. The resulting *p-*values were adjusted for multiple testing using the Benjamini–Hochberg false discovery rate (FDR) procedure (Benjamini & Hochberg, 1995), implemented using the *p.adjust()* function from the R package stats (method = “fdr”). SNPs with adjusted *p-*value < 0.05 were considered candidates [63].

For each method, the candidate SNPs identified across K values (K = 12-25) were used to construct a binary dataset, in which rows represented individual SNPs and columns represented K values. Each entry indicated whether a SNP was identified as a candidate (1) or not (0) at the corresponding level of structure value. The similarity between sets of candidate SNPs identified at different K values was quantified using the Jaccard similarity coefficient, calculated as the ratio of the number of shared candidate SNPs to the total number of unique candidate SNPs identified for each pair of K levels. Higher Jaccard similarity values indicate greater overlap in candidate SNP composition between K levels. The resulting pairwise similarity matrices were visualized as heatmaps.

### Adaptive loci identification

Potentially adaptive loci were identified using the unpruned genotype dataset to maximize the number of SNPs included in downstream analyses. Moreover, LD was relatively weak across the dataset and LD pruning resulted in only a limited reduction in the number SNPs. Three complementary approaches were used: LFMM, pRDA and gradient forest (GF) [64]. These analyses were performed sequentially, with the results of previous analyses informing subsequent steps as summarized in Fig. 2.

**Fig. 2.**
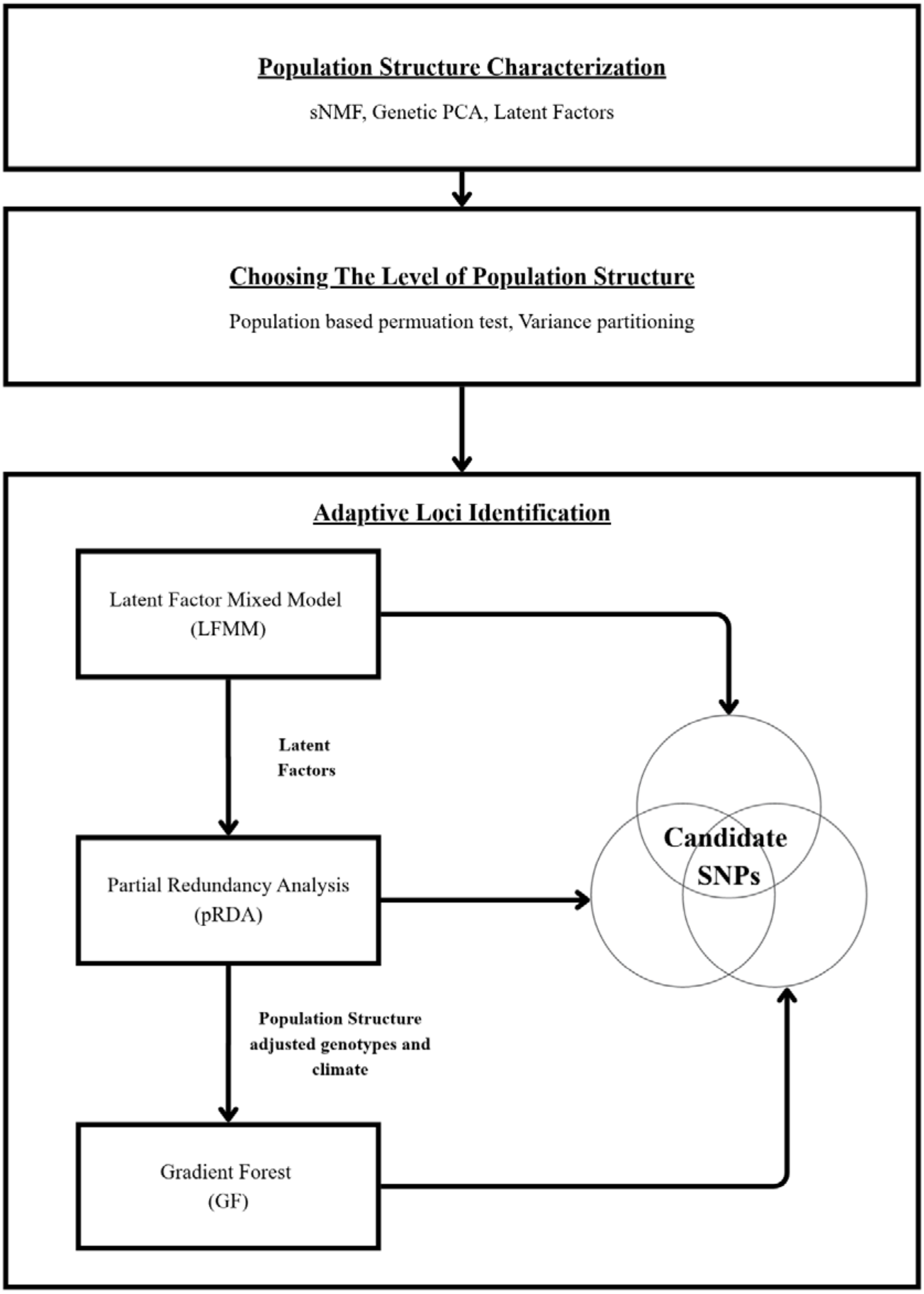
Overview of the analytical workflow for identifying candidate adaptive loci. The workflow includes the characterization of population structure, selection of the appropriate level of population structure for downstream analyses, and identification of candidate adaptive loci.

First, LFMM analyses were performed using the selected number of latent factors (K) to identify SNPs (adjusted p < 0.05) associated with climatic variation while accounting for population structure as described in the previous section.

These latent factors were then incorporated as conditioning variables in the pRDA model A (Table3). Candidate SNPs were identified using the criteria described in the section “Influence of the level of population structure on candidate SNP detection”.

Finally, to account for the population structure in the GF method both the genotype and climatic matrices were regressed on the selected latent factors, and the resulting residual matrices were incorporated into the GF analysis. The residual genotype matrix was obtained from the pRDA model using the *ordiYbar()* function from the R package vegan, (model = “partial”), while the residual climatic matrix was extracted using QR decomposition. These matrices were subsequently used as response and explanatory matrices, respectively, in the *gradientForest()* function from the gradientForest package v0.1.37 [64]. The model was fitted using 500 trees. This approach aimed to identify potentially nonlinear relationships between climatic variation and genetic variation after accounting for population structure.

In the GF analysis, candidate SNPs were identified based on empirical *p*-values calculated for each SNP against corrected cPCA axes (i.e. the residuals), using a null distribution derived from a set of putatively neutral SNPs as described in Lotterhos and Whitlock [65]. Putatively neutral SNPs were defined based on two criteria: i) their location at least 10 kb upstream or downstream of any annotated gene, according to the Gallus Enriched Gene Annotation (GEGA) database (https://gega.sigenae.org/) [66], and ii) presenting pairwise correlations between SNPs below 0.35 [67]. This filtering resulted in a dataset of 2,321 putatively neutral SNPs. An empirical *p*-value was calculated for each SNP and corrected cPCA axis combination, the GF *R*² statistic was compared with the corresponding null distribution. Empirical *p*-values were calculated as the proportion of neutral SNPs with *R*² values equal to or greater than the observed value. SNPs with empirical *p*-values < 0.05 were retained as candidate climate-associated SNPs for subsequent gene identification, following the approach described by Fitzpatrick et al. [68].

Thus, this workflow (Fig. 2) allowed the same latent factors to be used to account for population structure across the three approaches: they were used to identify climate-associated SNPs in LFMM, used as conditioning variables in pRDA, and used to adjust genotype and climatic matrices prior to GF analysis.

### SNP annotation and functional enrichment analysis

All SNPs in the unpruned dataset were annotated using the GEGA database to obtain *Gallus gallus* gene IDs, their corresponding human ortholog IDs, and associated chicken Gene Ontology (GO) annotations, (Biological Process, Molecular Function and Cellular Component). Gene coordinates and SNPs positions were converted to genomic ranges using the GenomicRanges package in R [69]. SNPs were assigned to protein-coding genes (PCG) if they were located within the gene boundaries or within 1,000 bp upstream or downstream of these boundaries, using the *findOverlaps()* function from the same package. Only PCG with NCBI annotation were retained resulting in a total of 9,485 genes.

Functional enrichment analysis was performed using the hypergeometric test implemented in the *gost()* function of the R package gprofiler2 [70]. Human orthologs of candidate genes identified by at least two of the three GEA methods were used as the input gene set. Of the 9,485 genes retained in the SNP annotation step, 8,230 had annotated human orthologs, which were used to define the background gene set. Enrichment analysis was performed using the *Homo sapiens* reference and this custom background. Functional annotation sources included gene Ontology categories (Biological Process, Molecular Function and Cellular Component), KEGG pathways, transcription factor targets and WikiPathways. Enrichment *p*-values were adjusted for multiple testing using false discovery rate (FDR) correction (Benjamini–Hochberg), with a significance threshold of 0.05.

## RESULTS

### Climate

The first four cPCA axes explained 89.40% of the total climatic variation across the geographical areas of origin of breeds. The distribution of individuals across the first four cPCA axes can be seen in (Additional File 1). The first cPCA axis (cPC1) accounted for 43.07% of this variation and separated breeds originating from warmer climates, such as Cote D’Ivoire (IVC) and Israel (BED), from breeds originating from colder climates, such as Norway (NOR), Russia (ORV) and Iceland (ICE). Precipitation-related variables such as Bio12, Bio13, Bio16, Bio18 and Bio19 contributed strongly to the second cPCA axis (cPC2), which separated breeds from Iceland (ICE), Norway (NOR) and Cote D’Ivoire (IVC) from those originating from Russia (ORV) and Isreal (BED). French breeds were more widely dispersed along the third and fourth cPCA axes (cPC3 and cPC4). Breeds with positive cPC3 scores were associated with climates characterized by greater annual temperature ranges (Bio7), higher temperatures during the warmest quarter (Bio8), and greater precipitation during the warmest quarter (Bio18). Along cPC4, breeds with positive scores were associated with climates characterized by greatest seasonal precipitation (Bio15) and elevation, whereas breeds with negative scores were associated with higher precipitation during the driest month (Bio14) and driest quarter (Bio17).

### Population structure characterization

The *F*_ST_ analysis revealed distinct genetic differentiation among breeds, with pairwise *F*_ST_ values ranging from 0.10 (IVC vs. BED) to 0.47 (GDV vs. NOR), with a mean pairwise *F*_ST_ of 0.25 (Additional file 1).

The sNMF analysis revealed 22 ancestry clusters as indicated by a plateau beginning in the cross-entropy curve at K = 22 (Additional file 2). At K = 2, a clear ancestral genetic gradient was observed, with some breeds predominantly associated with one ancestral component and others showing intermediate ancestry proportions (Fig. 3A). This pattern was consistent with the genomic PCA and the neighbor-joining tree results, both of which largely reflected the same genetic gradient among populations (Fig. 3B and 3C). Geographical proximity among breeds was not associated with greater genetic similarity as shown by the absence of any significant correlation between genomic and geographic distances (Mantel test: *r* = −0.13, *p* > 0.74).

**Fig. 3.**
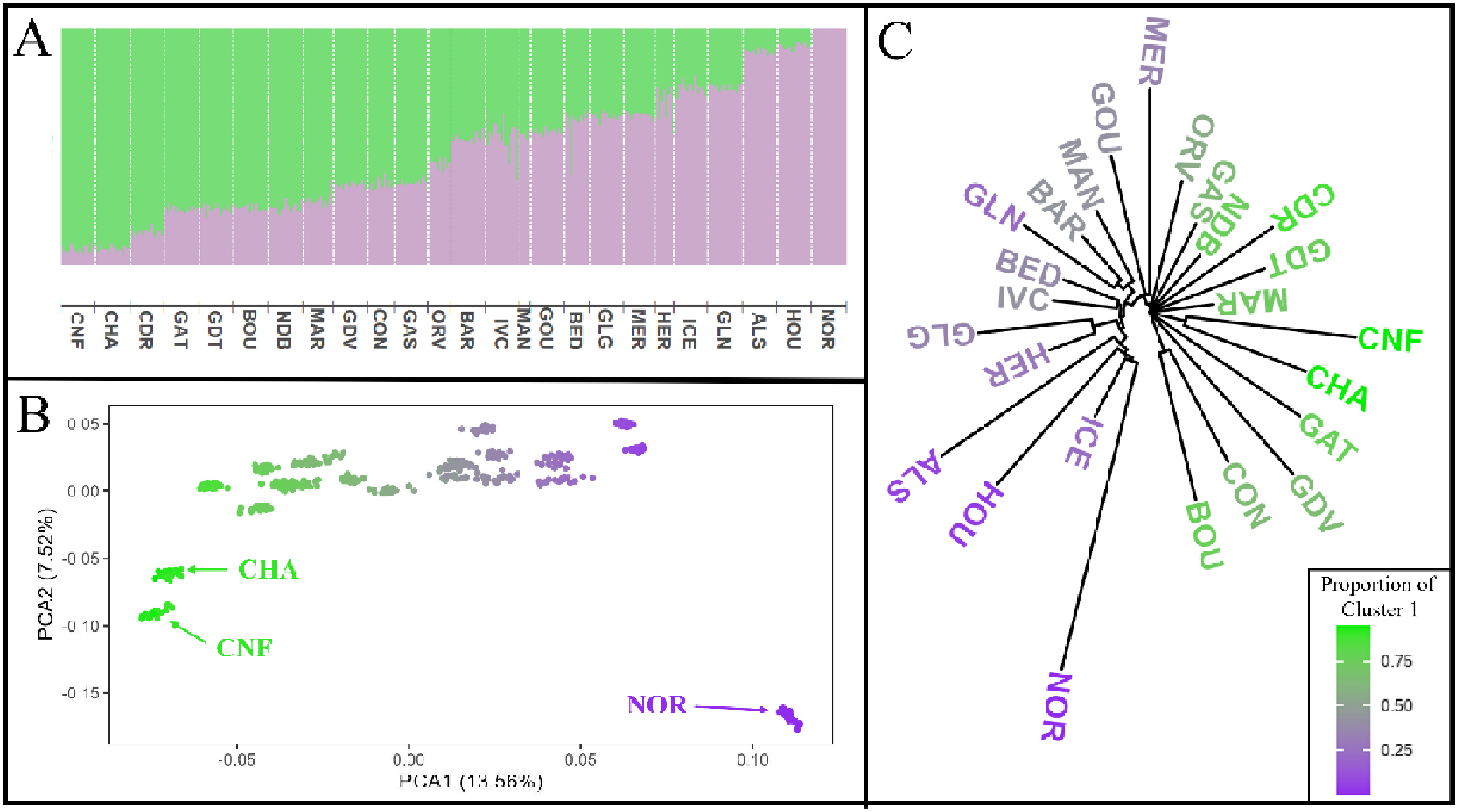
Population structure of 25 European local chicken breeds. (A) Individual genetic ancestry proportions estimated using sNMF at K = 2. (B) Principal component analysis (PCA) based on genomic data (PC1 vs. PC2). (C) Neighbor-joining tree. Individuals in the PCA and breeds in the neighbor-joining tree are colored according to their ancestry proportions assigned to the first genetic cluster at K = 2, based on individual-level and breed-average estimates, respectively.

The first RV coefficient test compared the association between climatic variation represented by the first four cPCA axes and the three measures of population structure (sNMF ancestry coefficients, gPCA and latent factors) across K values (K = 2 - 25) (Fig. 4). The strength of these associations differed among the three approaches, but generally increased with the number of Ks considered. Latent factors consistently showed the lowest RV coefficients with climate variation across all levels of K. The RV coefficients for sNMF clusters were lower than those for gPCA up to K = 21, but exceeded them from K = 22 onwards.

**Fig. 4.**
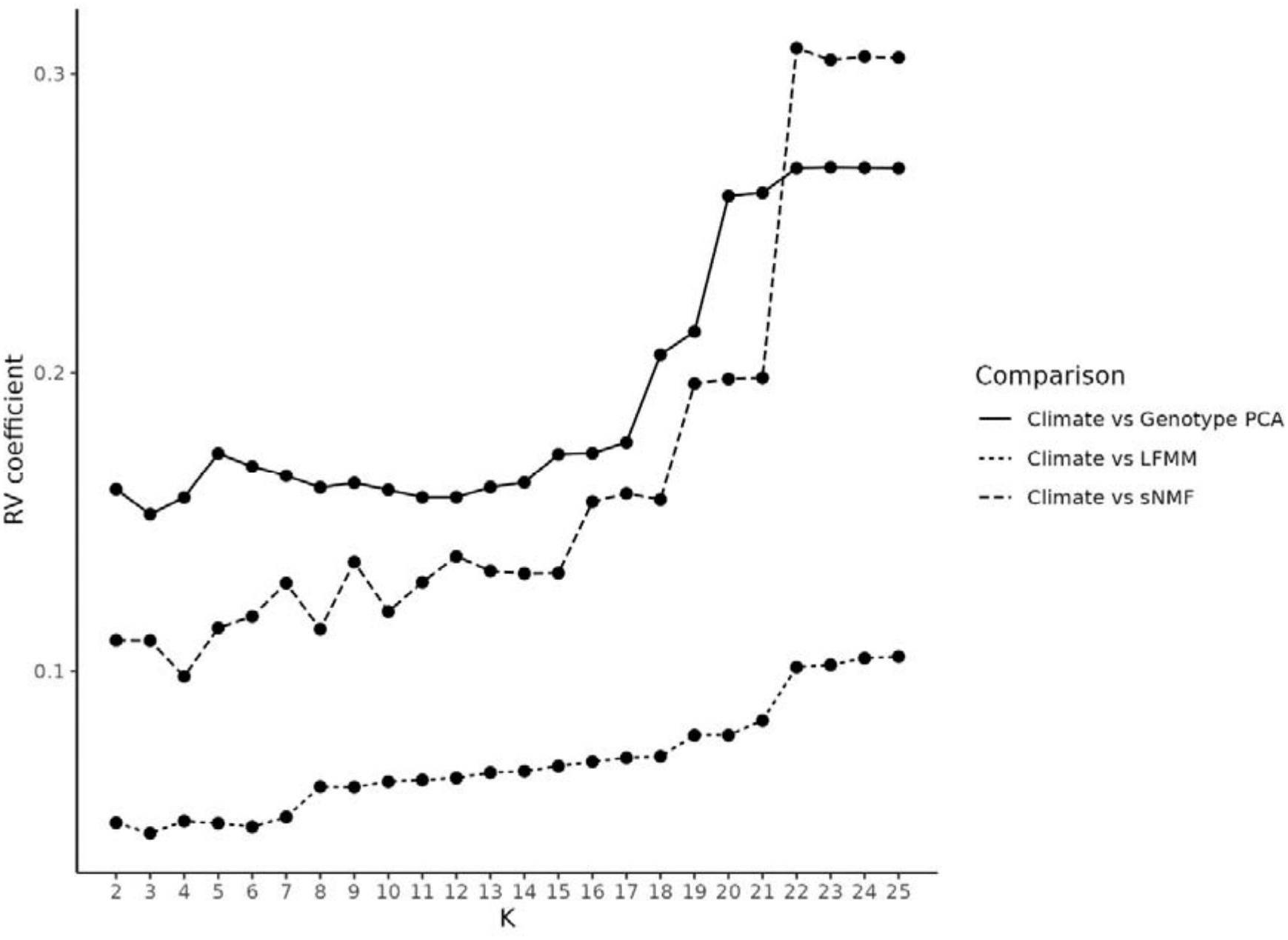
Associations between genomic and climatic axes across different levels of population structure. RV coefficients between ancestral coefficients, genomic principal components (gPCA), and latent factors, and climatic principal component (cPCA) axes, evaluated across different levels of population structure (K).

To assess whether latent factors provided a representation of population structure consistent with those obtained by sNMF ancestry coefficients and gPCA, a second RV coefficient test was performed across all K value levels (Fig. 5). Latent factors showed strong associations with both measures of population structure across all levels of K. The mean RV coefficient was 0.83 for sNMF ancestral coefficient, with the lowest value observed at K = 3 and K = 7 (RV coefficient 0.74). The gPCA showed a higher mean RV coefficient of 0.93, with the lowest value observed at K = 5 (RV coefficient = 0.82).

**Fig. 5.**
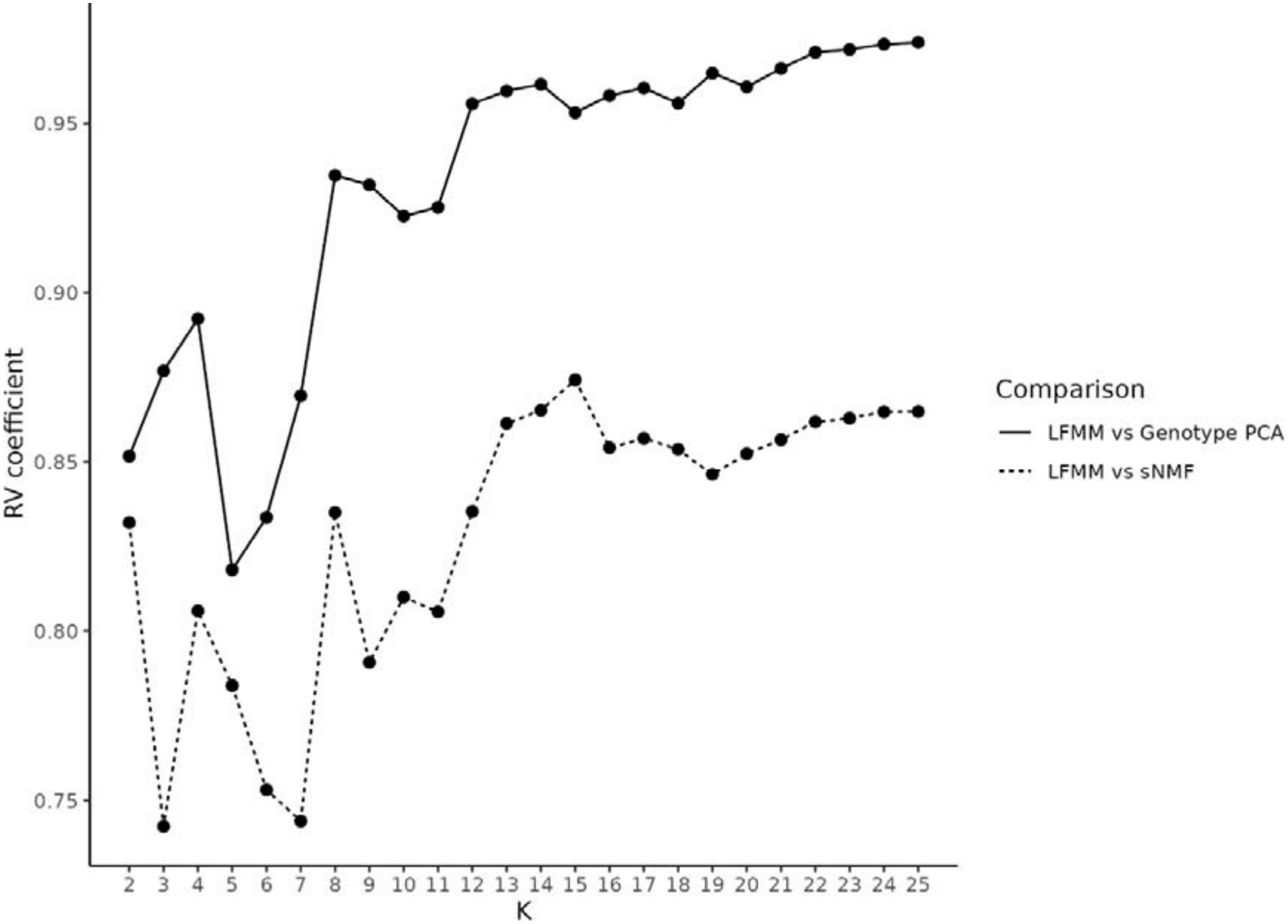
Associations between genomic ancestry coefficients, principal components and latent factors. RV coefficients between ancestral coefficients and genomic principal components (gPCA) and latent factors, evaluated across different levels of population structure (K).

### Choosing population structure level

#### Model significance

The adjusted R² of pRDA model A first reached significance at K = 12 (breed-based permutation test, *p* = 0.032). The model remained significant at all higher K values, with *p*-values decreasing as additional latent factors were included (Additional File 1).

#### Variance partitioning

The cPCA axes alone (model C) explained approximately 6.00% of the total genetic variation, whereas their contribution after conditioning on population structure (model A) decreased progressively from 5.08% at K = 2 to 2.67% at K = 25 (Fig 6). The increasing difference between models A and C reflects the amount of explained variance captured by the K latent factors. This reduction indicates that an increasing proportion of genetic variation associated with climate was also captured by latent factors representing population structure.

**Fig. 6.**
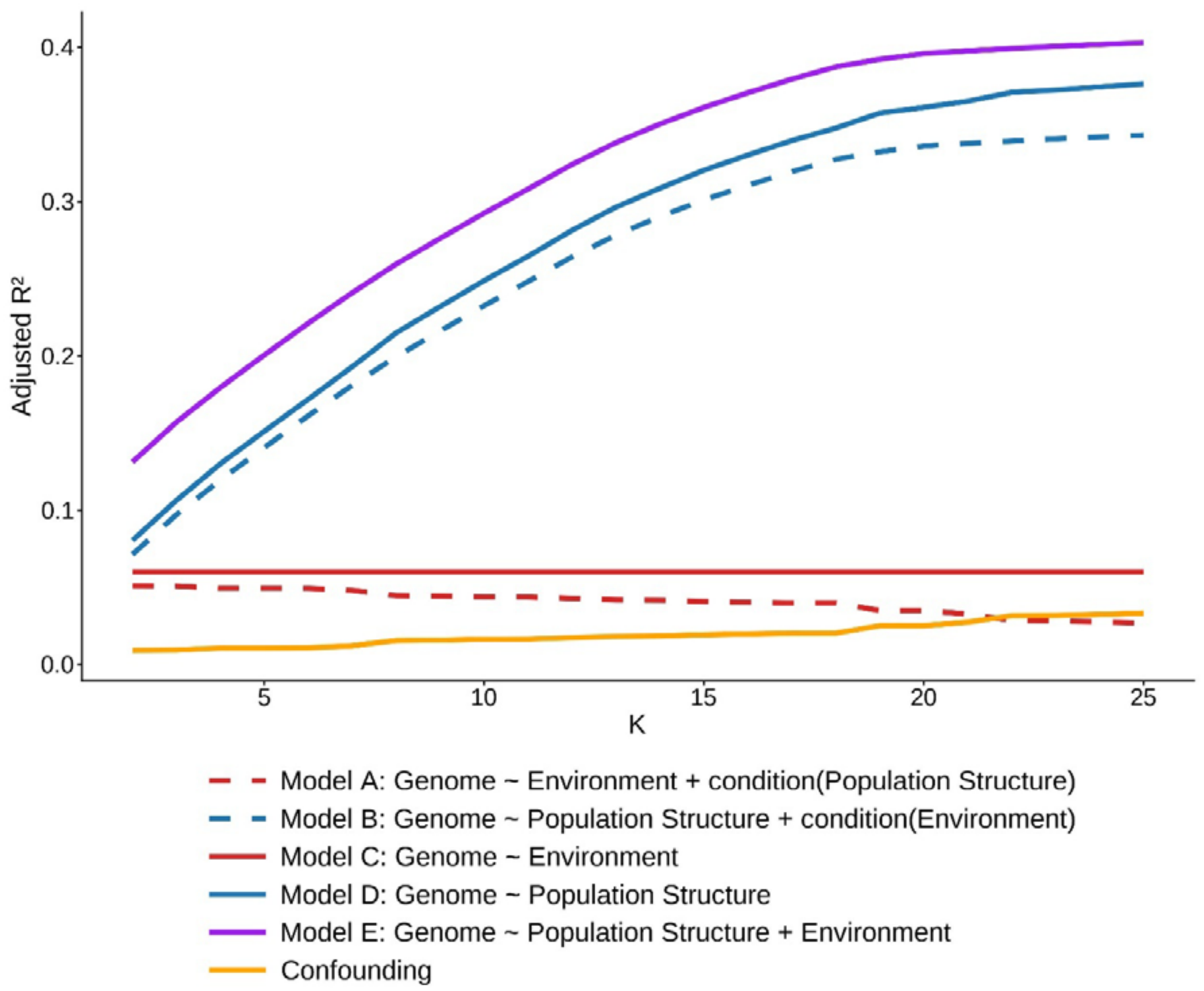
Variance partitioning across different levels of population structure. Variance partitioning of the conditioned component (explained by covariables), constrained component (explained by explanatory variables), and unconstrained component (residual inertia) across clustering levels (K = 2–25).

Models B and D represented the variance explained by the population structure (i.e. the latent factors), with or without conditioning on climatic variables, respectively. As K increased, the amount of variance explained by models B and D increased, reaching approximately 34.31% and 37.63%, respectively at K = 25, with model B remaining lower than model D at every level of population structure. The differences in the adjusted R^2^ between these two models also increased with K, reflecting the increasing proportion of genetic variation jointly explained by population structure and the environment.

The full model (model E) that included both population structure and environment, explained an increasing proportion of variation from 13.12% at K = 2 to 40.31% at K = 25.

Models B and E presented a similar trend across K values, with the increase in adjusted R^2^ in both models becoming progressively smaller beyond K = 18, suggesting that each additional latent factor added after K = 18 explained less additional variance. The confounding variation (i.e. variation that is shared between population structure and environment) increased gradually from K = 2 (0.91%) to K = 18 (2.02%). After K = 18, the part of variance which is confounded between population structure and climate followed a more pronounced increase until K = 25 (3.33%). This trend is similar to the one observed for RV coefficients (Fig. 3).

### Comparison of candidate SNPs detection across different levels of population structure

To assess the consistency of candidate SNPs detection, we compared the number of SNPs identified by LFMM and pRDA across different levels of latent factors (K = 12–25). Overall, pRDA identified a relatively consistent number of candidate SNPs across K values, whereas LFMM showed a comparable pattern up to K = 21, followed by a marked increase in the number of candidate SNPs identified from K = 22 onwards (Fig. 7). Based on the pairwise Jaccard similarity coefficients, three clusters could be distinguished for both pRDA and LFMM (Cluster 1: K = 12–18; Cluster 2: K = 19–21; and Cluster 3: K = 22–25), although this pattern was more pronounced in the pRDA (Fig 7B and 7D). The overlap in candidate SNPs between these three groups was further examined using Venn diagrams to determine whether the increase in the number of candidate SNP at higher K values, particularly for LFMM, resulted in the identification of additional candidate SNPs or predominantly reflected the recovery of SNPs already identified at lower K values.

**Fig. 7.**
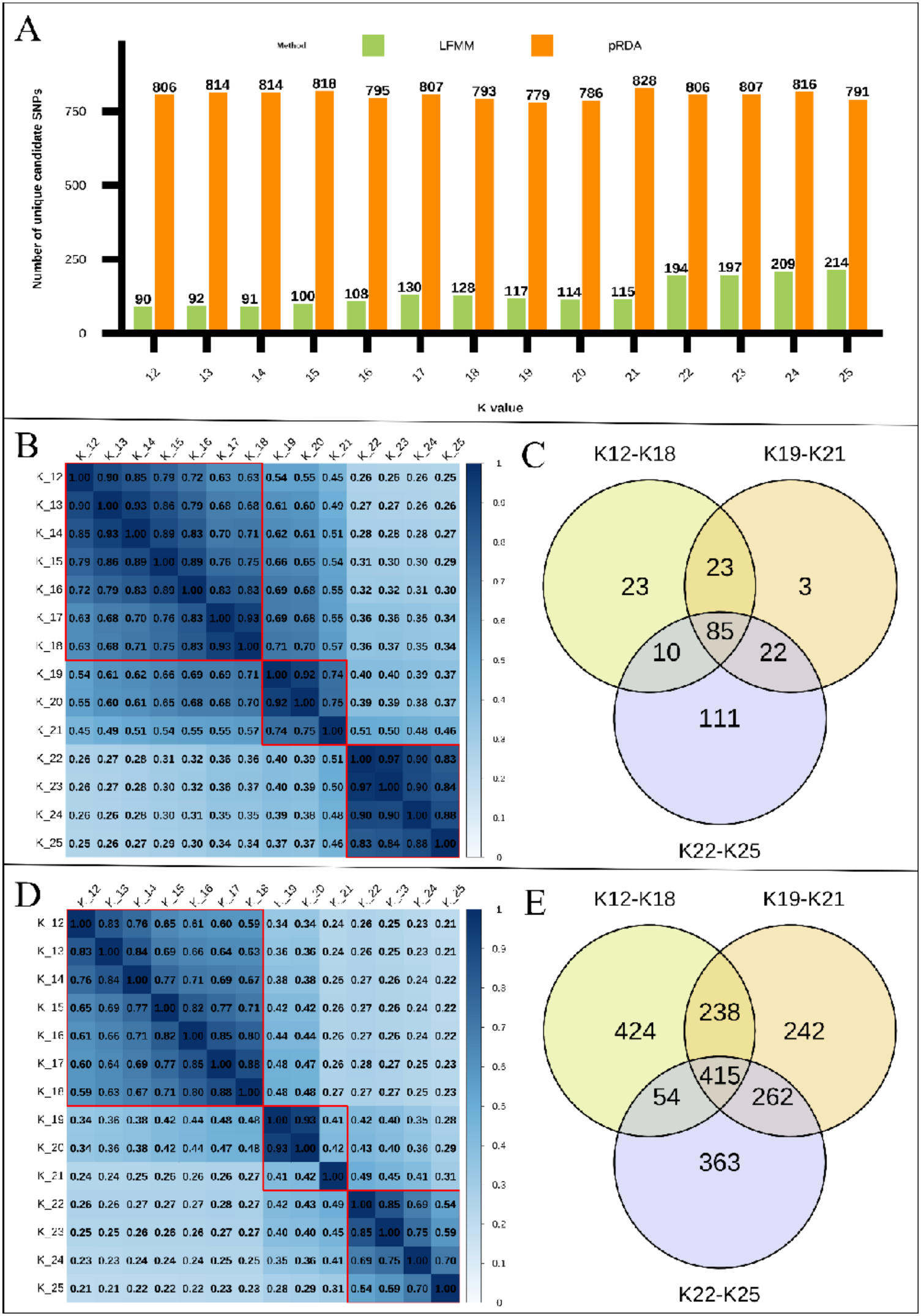
Comparison of candidate SNPs identified across different levels of population structure (K = 12–25). (A) Number of candidate SNPs identified by LFMM and pRDA at each K value. (B) Jaccard similarity heatmap showing the similarity between LFMM candidate SNP sets across K values. (C) Venn diagram illustrating the overlap of LFMM candidate SNPs among the three population-structure clusters. (D) Jaccard similarity heatmap showing the similarity between pRDA candidate SNP sets across K values. (E) Venn diagram illustrating the overlap of pRDA candidate SNPs among the three population-structure clusters.

For LFMM, clusters 1 and 2 identified 141 and 133 candidate SNPs, respectively, of which 105 were shared, indicating a high degree of overlap between the two clusters (Fig. 7C). Cluster 3, on the other hand, identified a substantially larger set of candidate SNPs (228), of which 111 SNPs were unique to this cluster (Fig.7C). These results indicate that the increase of number of SNPs from K = 22 onwards was driven by the identification of new candidates not detected at lower K values.

In contrast, for pRDA, a total of 1,131 candidate SNPs were identified in cluster 1, compared with 1,157 and 1,094 candidate SNPs in clusters 2 and 3, respectively. However, only 415 SNPs were shared among all three clusters (Fig. 7E), indicating considerable differences in the composition of candidate SNPs between clusters. Cluster 2 showed an intermediate pattern, with considerable overlap with both cluster 1 and 3. Despite the relatively stable number of candidate SNPs across K values, pRDA appeared to be more sensitive than LFMM to the number of latent factors, with a substantial number of SNPs being unique to each cluster.

To better understand the differences in candidate SNP detection across K values, we examined how the distribution of individuals along the latent factors changed with increasing K (Additional File 2) At K ≤ 18, individuals clustered according to breed, suggesting that the latent factors primarily captured broad-scale population structure associated with breed differentiation. However, for K > 18, this pattern began to change, with breed-level clustering becoming less apparent and latent factors increasingly separating individuals within breeds.

Taken together, these results suggest that accounting for increasing levels of population structure reduced the proportion of genetic variation uniquely explained by climate, while increasing both the proportion explained by population structure and the shared fraction between the two. Beyond K = 18, the additional variance explained by incorporating further latent factors became progressively smaller. Based on these patterns, K = 18 was selected for subsequent analyses.

**Adaptive loci identification:**

At K=18, LFMM identified a total of 128 candidate SNPs, of which 81 were associated with known PCG in chickens, whereas pRDA identified 793 candidate SNPs, of which 472 were associated with PCG (Fig. 8). In pRDA analysis at K = 18, environmental variables conditioned on population structure explained 3.98% of the genetic variation, whereas population structure conditioned on environment explained 32.75%. An additional 2.02% of the variation was confounded and could not be uniquely attributed to either environmental variables or population structure.

**Fig. 8.**
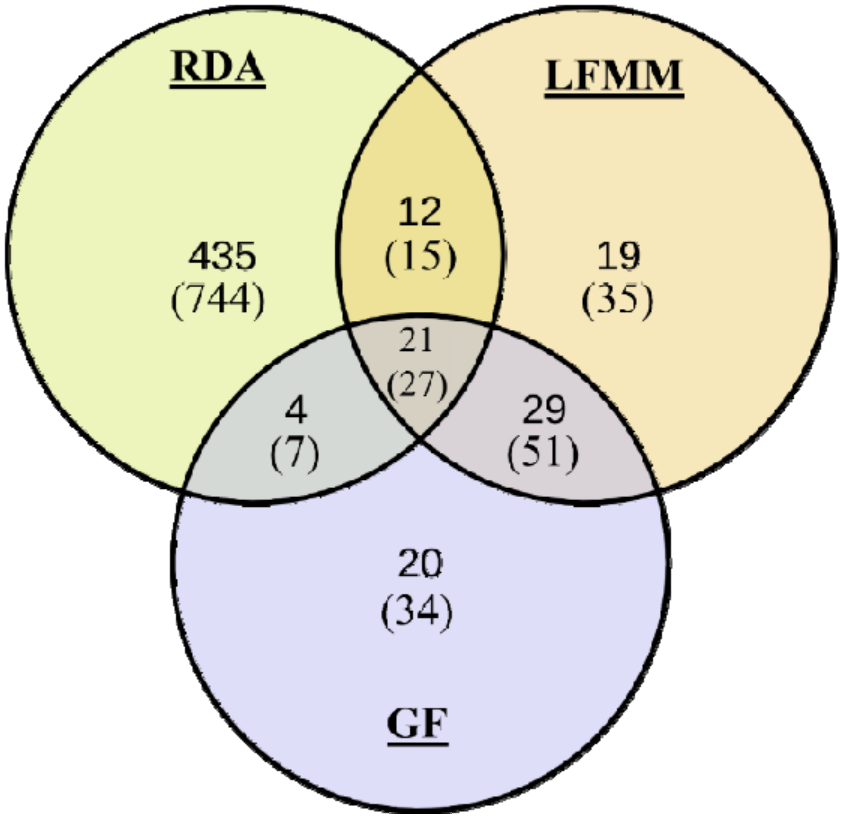
Overlap of adaptive SNPs and protein-coding genes identified by three complementary methods at K = 18. Venn diagrams showing the overlap of adaptive SNPs (numbers in parentheses) and protein-coding genes (numbers without parentheses) identified by partial redundancy analysis (pRDA), latent factor mixed models (LFMM), and gradient forest (GF) at K = 18.

Of the 45,212 SNPs initially included in the GF model, only 4,541 had some predictive power with the cPCA axes (i.e. positive R²). Of these, 215 SNPs met the criteria required to construct the null distribution. GF analysis ultimately identified 119 candidate SNPs, including 74 associated with chicken PCG.

Additional File1lists the individual SNPs and genes identified by LFMM, pRDA and GF, respectively. Overall, 100 SNPs and 66 genes were identified by at least two of the three GEA methods, including 27 SNPs and 21 genes detected by all three methods (Fig. 7; Additional File 2).

Of the 66 genes identified by at least two of the three methods, 59 had a human ortholog. Gene ontology enrichment analysis identified a single significantly enriched term within the cellular component category: the pyruvate dehydrogenase complex (PDC) (adjusted *p*-value < 0.05). Two of the three genes annotated to this term in the background gene set, were identified as candidate genes by at least two methods (*DLAT* and *PDHX*).

Of the 21 genes identified by the three methods, 20 had a human ortholog. GO enrichment did not identify any functional enriched terms. However, it is noteworthy that three of these genes (*SYT1*, *RIMS2* and *RIMBP2*), located chromosomes 1, 2 and 15, respectively, encode proteins that function together as core molecular machinery at the presynaptic active zone to coordinate fast, calcium-triggered neurotransmitter release [71]. Protein–protein association analysis using STRING [72] further revealed a high-confidence association between RIMS2 and RIMBP2 (confidence score > 0.7, data not shown).

Four other genes (*BCO2, TEX12, DLAT* and *IL18*) were identified by all three methods within a 56 kb region on chromosome 24. Three candidate SNPs were associated with *BCO2*, two located within the gene (*rs13725199* and *rs13725203*) and one located 384 bps downstream (*rs14297630*). These three SNPs had the lowest *p*-values among the candidate SNPs identified by LFMM.

In the GF analysis, SNPs associated with *BCO2* and *TEX12* showed their strongest associations with cPC4, whereas the SNP associated with *IL18* showed the strongest association with cPC3. SNPs associated with *DLAT* had equally strong associations with cPC2, cPC3, and cPC4 in the GF results. The relationships between individual genotype values adjusted for population structure and the corresponding climatic PCs are shown in Fig. 8.

A pronounced negative relationship between population structure-adjusted genotype values and cPC4 was observed for rs13725199 (BCO2) (Fig. 8A). Most individuals from French local breeds carried the same genotype, indicating that this SNP was nearly fixed in these populations, which explains the clustering of individuals from French breeds. Furthermore, the negative trend observed along cPC4 reflects the relationship between genotype and climatic variation after accounting for population structure in our analyses. As each of the individuals within the French population has the same initial genotype, the linear decrease observed along cPC4 in the French breeds is the direct result of adjusting for population structure (Fig. 9A).

**Fig. 9.**
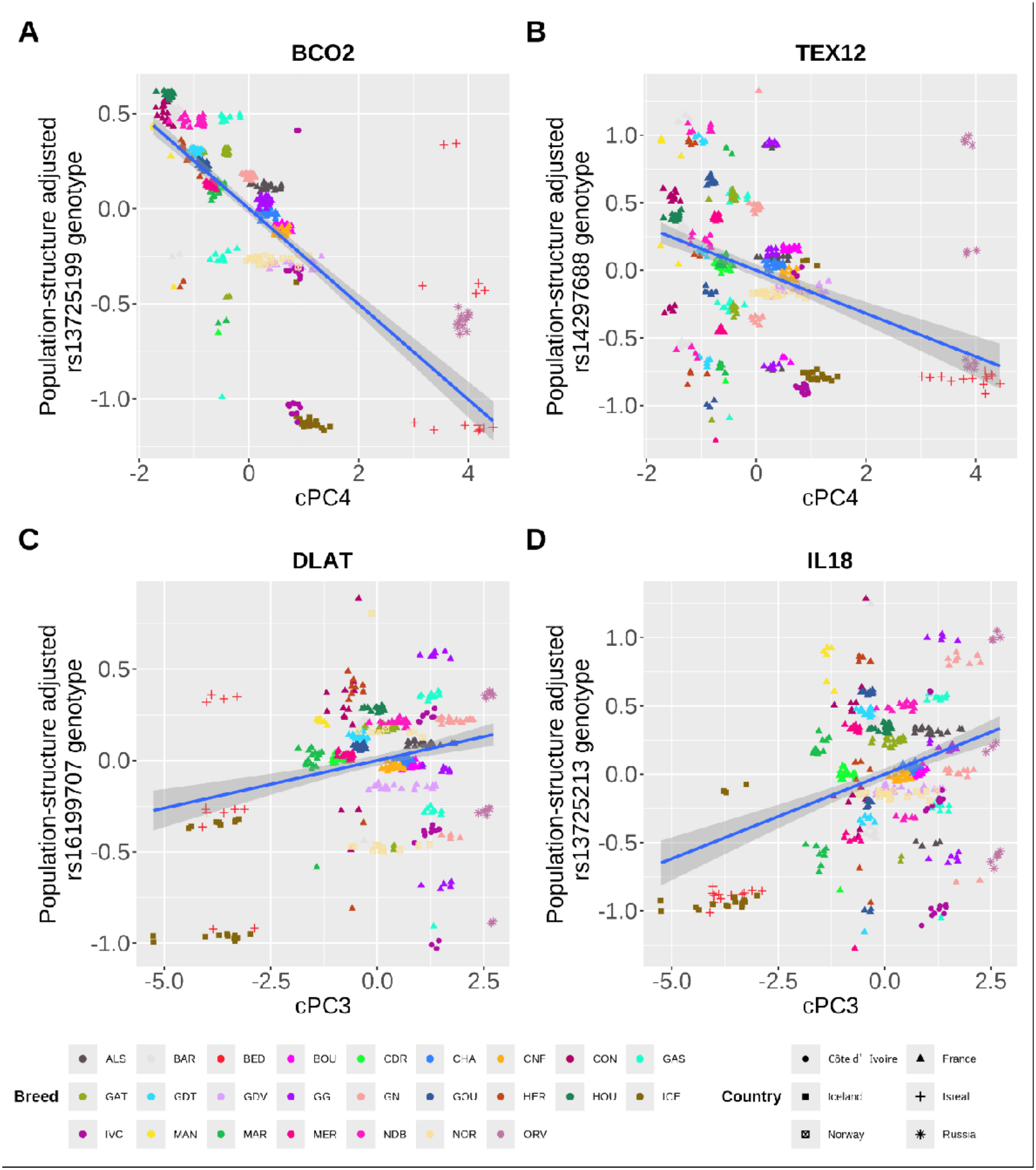
Distribution of adjusted genotypes across climatic principal components for genes within the Chr 24 selective sweep. Distribution of population structure adjusted genotype values across cPC3 or cPC4 for the genes identified within the Chr 24 selective sweep (*BCO2, TEX12, DLAT,* and *IL18*).

The relationship between adjusted genotype and the corresponding cPCs were less pronounced for the SNPs located within *TEX12, DLAT* and *IL18*, with a greater dispersion of individual values (Fig. 9B-D). Compared with the SNP located within BCO2, these SNPs presented a greater genetic variation both within breed and within country, with all three possible genotypes present in many breeds.

## DISCUSSION

The workflow described in this study was designed to address key methodological challenges associated with applying landscape genomic approaches to local breed populations, particularly those arising from their substantial genetic differentiation and restricted geographical distribution.

The mean pairwise *F*_ST_ of 0.25 reflects substantial genetic differentiation among the breeds included in our study, consistent with the levels of differentiation previously reported across livestock species. For example, SNP-based pairwise *F*_ST_ values ranging from approximately 0.05 to 0.26 have been reported among local populations of sheep, horses, goats, pigs and chickens [73]. This highlights that substantial genetic differentiation is not unusual among livestock breeds and represents a major methodological challenge when applying landscape genomics to local breeds.

The restricted geographical distribution of local breeds increases the potential for confounding between population structure and climatic variation as genetically differentiated populations may also be associated with distinct climatic conditions [43]. However, our results showed that the strength of this association depended on the method used to characterize population structure. Confounding between population structure and climatic variation is likely to occur in landscape genomics studies of local breeds, particularly when genetically distinct breeds are geographically isolated and exposed to contrasting climatic conditions [3, 41, 74–76]. However, few of these studies have explicitly investigated the relationship between climatic variation and population structure. To the best of our knowledge, this is the first study to directly quantify this relationship in local breeds. The RV coefficients between each representation of population structure (sNMF ancestry coefficients, gPCA, and latent factors) and the climatic variables not only highlight the correlation between population structure and climate but also illustrate how the strength of this correlation depends on the method used to characterize population structure and the value of K considered. Our results show that, regardless of the method used, the correlation with climate increases with increasing K values. Latent factors consistently showed the weakest association with cPC scores across all K values. This was not unexpected, since latent factors in LFMM models are intended to capture patterns of genetic variation among individuals that are not explained by the environmental predictors [43]. However, latent factors may also account for genetic variation unrelated to ancestral population structure. To investigate this possibility, a second RV coefficient analysis was performed and revealed high coefficients between the latent factors and both gPCA and ancestry coefficients. These results suggest that the latent factors capture much of the population structure identified by traditional approaches, while showing weaker correlations with climatic variables.

Our findings reinforce the decision to use LFMM-derived latent factors to account for population structure in both pRDA and GF analyses. As previously described for pRDA in a landscape genomic study investigating climate adaptation in local sheep breeds [75] and for GF in studies of genomic offset [77, 78]. Latent factors not only showed the weakest correlations with climatic variables, but also provided a consistent representation of population structure across the three landscape genomic methods, improving the comparisons of their results. This highlights that different approaches to characterizing population structure are not equivalent, even when they capture similar patterns of genetic variation, and underscores the importance of considering their respective correlations with environmental variables when selecting a representation of population structure for landscape genomic analyses.

### Impact of the choice of K

#### Model significance

The significance of pRDA models is commonly assessed using the *anova.cca()* function from the vegan package [62]. However, the default permutation procedure operates at the individual level across environmental variables. Such individual-level permutation may not be appropriate for highly structured populations, as observations from individuals belonging to the same population may not be independent, potentially leading to unreliable assessments of model significance. One way to address this concern would be to use population-level allele frequencies instead of individual genotypes [29, 79]. However, this approach reduces the number of observations, potentially limiting statistical power.

Instead of using population-level allele frequencies, we implemented a breed-based permutation procedure designed to preserve the breed-level sampling structure to assess the significance of our pRDA models. During permutations, individuals from the same population remained associated with a common climatic zone.

Using this approach, the first significant pRDA model was identified at K = 12. We hypothesize that, at lower K values, residual genetic variation remained insufficiently accounted for, potentially contributing to spurious genotype-environment associations. The inclusion of greater levels of population structure enabled the model to reveal a statistically significant amount of variation associated with the environmental variables. This highlights the importance of accounting for population structure at an appropriate level, as insufficient correction may reduce the ability of models to detect genuine signals of environmental adaptation.

#### Variance partitioning

Although conditioning on 12 latent factors resulted in a statistically significant pRDA model, this does not necessarily imply that population structure was adequately accounted for. Variance partitioning provides a framework for disentangling the independent and shared contributions of population structure and environmental variables to genomic variation and thus, was used to narrow down the appropriate level of population structure for identifying adaptive loci [29].

The variance partitioning results indicated that, between K = 12 and K = 18, the inclusion of additional latent factors allowed a greater proportion of genomic variation to be accounted for by population structure while largely retaining the explanatory contribution of environmental variables. Beyond K = 18, the proportions of variation explained by models B and E began to plateau, whereas the fraction shared between population structure and climatic variables continue to increase. This suggests that additional latent factors contributed progressively less to explaining genetic variation independently of climatic variables. Thus, K = 18 appeared to represent a reasonable compromise between accounting for population structure and retaining environmentally associated genomic variation.

#### Comparison of candidate SNPs across K values

To understand how the choice of K influenced the identification of candidate SNPs we investigated the SNP detection consistency across K values ranging from 12 to 25. Three distinct clusters emerged in the Jaccard similarity heatmaps of candidate SNPs for both LFMM and pRDA.

The comparison of candidate SNPs across the three clusters revealed that pRDA was more sensitive to changes in K than LFMM, suggesting that the two methods respond differently to changes in the number of latent factors used to account for population structure. Interestingly, the first major shift in the consistency of candidate SNP detection in both methods appeared to coincide with changes in the genetic structure captured by the latent factors. Up to K = 18 latent factors primarily captured genetic differentiation among breeds, whereas at higher K values they appeared to capture increasingly fine-scale within-breed variation. Another shift in candidate SNP consistency occurred at K = 22, coinciding with a marked increase in the number of candidate SNPs identified by LFMM, as well as a stronger relationship between population structure and climatic variables, as indicated by the RV coefficient analysis. Given that the latent factors at this stage appeared to primarily distinguish individuals rather than breeds, the increase in candidate SNPs raised questions about what SNPs are identified at this higher level of K’s by LFMM. Taken together, these observations further support K = 18 as a reasonable level of population structure for identifying candidate adaptive SNPs, as it captures genetic differentiation primarily among breeds, maintains relatively consistent candidate SNP detection across methods, and avoids the stronger correlations between population structure and climatic variables observed at higher K values.

#### Identification of candidate adaptive loci

The three GEA methods employed in this study provided complementary perspectives on genotype–environment associations, allowing for the identification of univariate, multivariate and potentially nonlinear relationships. Combining approaches with different strengths and limitations can help to reduce the risk of drawing incomplete or biased conclusions [28, 32, 33]. Comparing the overlap between methods can therefore be used as an additional criterion to prioritize robust genotype-environment associations. Nevertheless, the use of method-specific thresholds remains a limitation, as differences in candidate identification criteria can influence the degree of overlap between methods and complicate direct comparisons of their results.

Unlike LFMM and pRDA, GF does not provide an explicit framework for accounting for population structure. Different approaches to addressing this limitation have been proposed, particularly in the context of genetic offset studies [80]. These studies used latent factors either as confounding variables alongside the environmental variables within the GF models [77, 78] or to account for population structure prior to GF modelling using the residuals of SNP allele frequencies obtained after fitting a linear model against latent factors as the response variables [81].

Our approach was similar to that prosed by Camus et al. in 2024 [81] with the important difference that population structure was accounted for in GF by extracting both the residual genotype and environmental matrices from the pRDA model and using these as inputs for the GF analysis.

#### Biological interpretation of candidate adaptive loci

Overall, the individual GEA methods identified a large number of candidate SNPs and associated genes, but as expected, focusing on the overlap between methods substantially reduced this number. The functional analysis of the genes identified highlighted few biological functions potentially relevant to climatic adaptation. Of particular interest is the overrepresentation of genes encoding components of the pyruvate dehydrogenase complex (PDC), which is particularly interesting in the context of climate adaptation. Playing a central role in cellular energy metabolism, the PDC, links the glycolytic pathway to the oxidative pathway of the tricarboxylic acid (TCA) cycle [82]. Its involvement in metabolic adaptation to environmental stress has been reported across several species and in response to different stressors. In livestock, heat stress has been associated with alterations in energy metabolism and the regulation of PDC-associated pathways, with tissue-specific responses [83, 84]. The importance of PDC in metabolic adaptation to oxygen limitation has also been demonstrated in mice, where increased PDC flux during chronic hypoxia improved subsequent acute hypoxic tolerance [85].

In chicken, the *DLAT* gene, which encodes a component of the PDC, has previously been associated with the response to acute heat stress, with two independent studies supporting increased expression of this gene in the liver of heat-stressed animals [86, 87]. Collectively, these findings suggest that genetic variation in components of the PDC may be relevant to metabolic adaptation to climatic conditions in chicken. However, the interpretation of the potential adaptive role of *DLAT* is complicated by its genomic location. This gene lies within a 56-kb region on chromosome 24 containing three other candidate genes identified by all three GEA methods (IL18, TEX12 and BCO2). Genes within this region have been repeatedly identified in studies of selection scans in chickens, including a study of Chinese indigenous breeds in which the authors suggested a potential role in adaptation to cold environments [20].

Among these genes *BCO2* is of particular interest, as the three SNPs associated with this gene had the lowest *p*-values in the LFMM analysis. *BCO2* encodes a mitochondrial carotenoid-cleaving dioxygenase involved in carotenoid and retinoic acid metabolism, and its genetic variation is well known to determine yellow versus white skin pigmentation in chicken [88–90]. The gene has been identified as a target of selection in numerous avian species [91, 92] including during chicken domestication [93] with the yellow skin allele originating from introgression from the grey junglefowl (*Gallus sonneratii*) [94]. Beyond *BCO2* role in pigmentation, experimental evidences suggest that the yellow skin allele promotes carotenoid storage in tissues and eggs, potentially providing an advantage when dietary carotenoids are limited [95]. However, the interpretation of the association between *BCO2* and climatic variation is complicated by historical selection for skin pigmentation. The allele-frequency distribution of the three SNPs associated with *BCO2* closely reflected differences in skin pigmentation between French breeds, which predominantly have white skin, and non-French breeds, which predominantly have yellow skin.

In domestic populations, the effects of human-mediated selection can be difficult to disentangle from those of environmental adaptation. This is because breeds with different selection histories often originate from geographically distinct regions, meaning that allele-frequency differences associated with artificial selection may also correlate with climatic variation. In the case of *BCO2*, our results study cannot distinguish between climatic selection and other selective or historical processes, which likely contributed to the observed allele-frequency differentiation.

The other genes within the same selective sweep region also have potentially relevant biological functions. *IL18*, for example, has been proposed as a candidate gene involved in the adaptation of chickens to tropical - hot and arid environments [14, 96]. Beyond its potential role in climatic adaptation, *IL18* has an established immunological function, encoding a pro-inflammatory cytokine that promotes T-cell activity and stimulates interferon-gamma (IFN-γ) production, thereby contributing to cell-mediated immune responses [97, 98]. This is particularly relevant in the context of thermal stress, as exposure to high ambient temperatures can alter immune function in chickens, including the expression of pro-inflammatory cytokines such as IL-18 [99]. Evidence from cattle also suggests a potential involvement of *TEX12* in thermal adaptation, with differences in promotor methylation and gene expression reported between cattle with contrasting heat tolerance [100]. Nevertheless, given the physical proximity of these four genes, it remains difficult to determine whether the associations detected reflect independent adaptive processes or linkage with variants under selection at a single locus.

Several other candidate genes identified in our study have previously been implicated with cellular responses to environmental stress. Among these, *STIM1*, identified by both LFMM and GF, encodes an endoplasmic reticulum calcium sensor involved in calcium signaling and temperature sensing [101–103]. In mice keratinocytes, *STIM1* contributes to skin temperature sensing and the activation of downstream sensory neurons, while in chicken hepatocellular carcinoma cell line, heat stress was shown to reduce *STIM1* expression [104].

Another interesting candidate, the *NLK* gene, identified by both pRDA and LFMM, is involved in the regulation of the Wnt signaling pathway. In chickens, *NLK* has previously been associated with body weight and the immune system [105, 106], while experimental studies in other species have highlighted a potential cellular involvement into the response to environmental stress, including osmotic stress [107–110].

Among the genes identified by all three methods, three genes presented related functional activity in calcium-dependent neurotransmitter release (*SYT1*, *RIMS2* and *RIMBP2*). Their location on three different chromosomes excludes local linkage disequilibrium as an explanation for their joint identification and suggests a potential involvement of neuronal signaling in climatic adaptation. Experimental studies in *Drosophila* have demonstrated the importance of presynaptic calcium homeostasis in maintaining synaptic transmission under thermal stress [111, 112]. Evidence from livestock also supports a potential link between neurotransmitter release and climatic adaptation. In broiler, *SYT1* expression was found to differ between birds exposed to high temperature under contrasting wind conditions [113]. Furthermore, *SYT1* has been identified as a candidate gene under selection in high-altitude populations of goats, sheep and tree sparrows [114–116]. These findings are particularly relevant given the association of SYT1 with cPC4 in our GF analysis, a climatic component largely influenced by elevation and precipitation seasonality (Bio 15). Interestingly, RIMS2 has also recently been implicated in local adaptation in yellow warblers, with allele frequencies at an intronic SNP significantly associated with isothermality (Bio 3) [117]. Collectively, these observations suggest that genetic variation affecting calcium-dependent neurotransmitter release may contribute to adaptation to environmental stress.

## Conclusion

This study aimed to investigate the challenges of applying landscape genomics to local breeds, where strong population structure and restricted geographical distributions can lead to confounding between genetic structure and climatic variation. First, we showed that latent factors were able to capture similar patterns of population structure to those obtained using traditional approached, such as gPCA and ancestry coefficients, while presenting weaker correlations with climatic variables. Second, we highlighted the relevance of population-based permutation tests to maintain the underlying data structure when assessing the significance of pRDA models on highly structured datasets. Third, we described the value of combining model significance, variance partitioning across several levels of population structure and visual interpretation of population structure to inform the choice of the appropriate level of population structure to include within landscape genomic models. Finally, we described a potential method to accounting for population structure within GF models.

Using this workflow, we identified 66 candidate genes shared by at least two of the three GEA methods. However, even after accounting for population structure, the interpretation of candidate adaptive genes requires careful consideration. As illustrated for *BCO2*, human-mediated selection and breed history can produce allele-frequency patterns which follow the same gradient as climatic variables, making it difficult disentangle climatic adaptation from other evolutionary and artificial selection processes. Nevertheless, several other candidate genes including *STIM1, SYT1, RIMS2, RIMBP2,* and *NLK* have biological functions potentially relevant to climatic adaptation. Future studies combining broader geographic sampling and functional validation will be necessary to establish their contribution to adaptation to local environmental conditions.

Overall, the workflow presented in this study provides a framework for improving the robustness, reliability, and biological interpretation of genotype-environment associations in highly genetically and geographically structured populations. Such a framework could contribute to better exploit the genetic diversity of local breeds to address the challenges posed by climate change.

## Additional files

**Additional file 1:** Supplementary tables. Excel workbook (.xlsx) containing supplementary tables supporting the results presented in this manuscript. The workbook comprises multiple worksheets providing detailed information on pairwise breed Fst values and SNPs and genes identified by method and all together.

**Additional file 2:** Supplementary figures. Word document (.docx) containing additional supporting figures.

## Declarations

### Ethics approval and consent to participate

The present study was based exclusively on the analysis of genotyping data derived from DNA samples collected within the framework of previous research projects. Consent from the animal owners was obtained at the time of the original sampling. No live animals were samples sampled or euthanized as part of the present study; therefore, no additional animal ethics approval was required.

### Consent for publication

Not applicable

### Availability of data and materials

The datasets used within the manuscript can be found at https://doi.org/10.57745/9YQZMB and all code associated with the conclusions made within of this article can be found at CaKroger/Landscape_genomics_applied_to_local_breeds.

### Authors’ contributions

CK: Data Analysis, Writing – original draft;

MS: Funding Acquisition, Conceptualization, Writing – review and edit;

RR: Funding Acquisition, Conceptualization, Writing – review and edit

MTB: Data Acquisition of BIODIVA samples, Writing – review and edit

LNGE: Data Acquisition of Cote d’Ivoire samples; – review and edit

YGCV: Data Acquisition of Cote d’Ivoire samples; – review and edit

AA: Conceptualization, Writing – review and edit

TZ: Funding Acquisition, Conceptualization, Writing – review and edit

GR: Funding Acquisition, Conceptualization, Writing – review and edit

## Acknowledgements

The authors would like to thank the employees at the **CRB @BRIDGe** (Jouy-en-Josas) which manages genomic resources (BAC banks, blood samples, tissues, DNA, etc.) for used within this study, and continual thank you to the farmers who raise and maintain local breed population preserving such a valuable genetic resource.

