## Additional_file_2 for "Landscape genomics applied to local breeds: disentangling population structure and environmental effects in the search for adaptive loci"

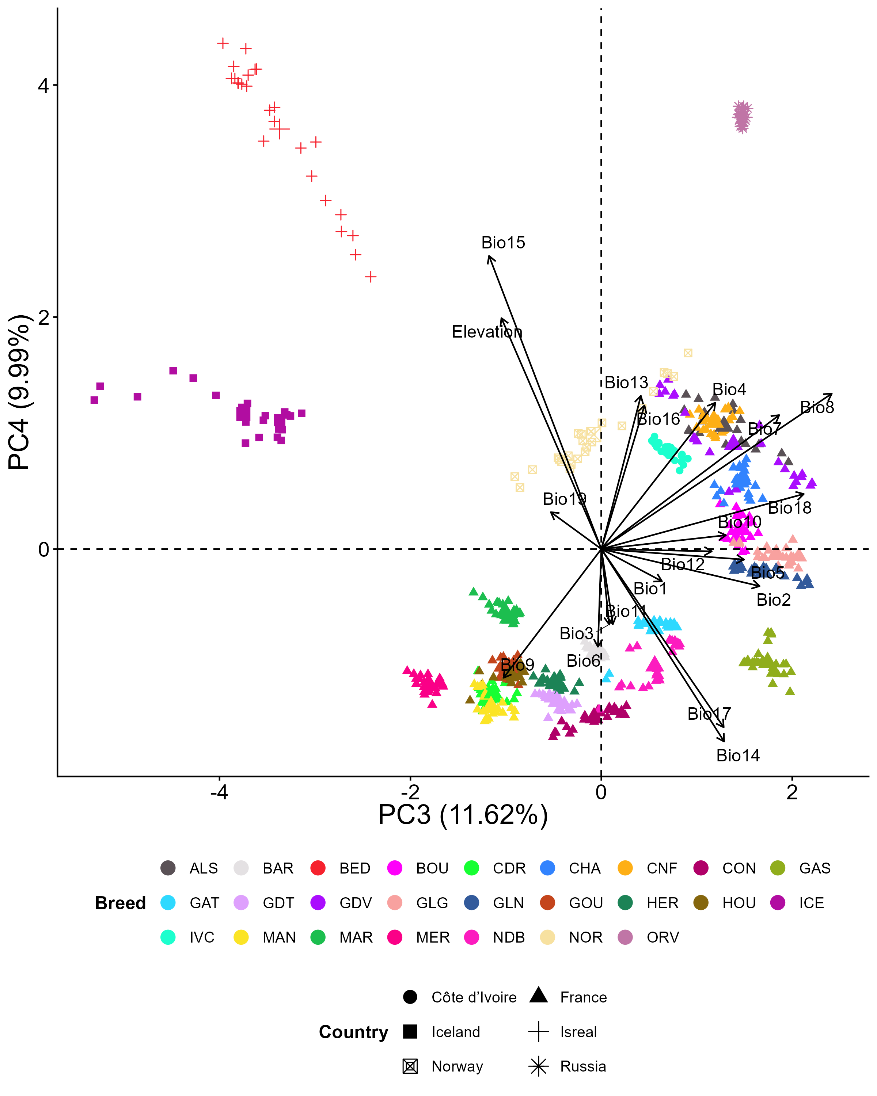

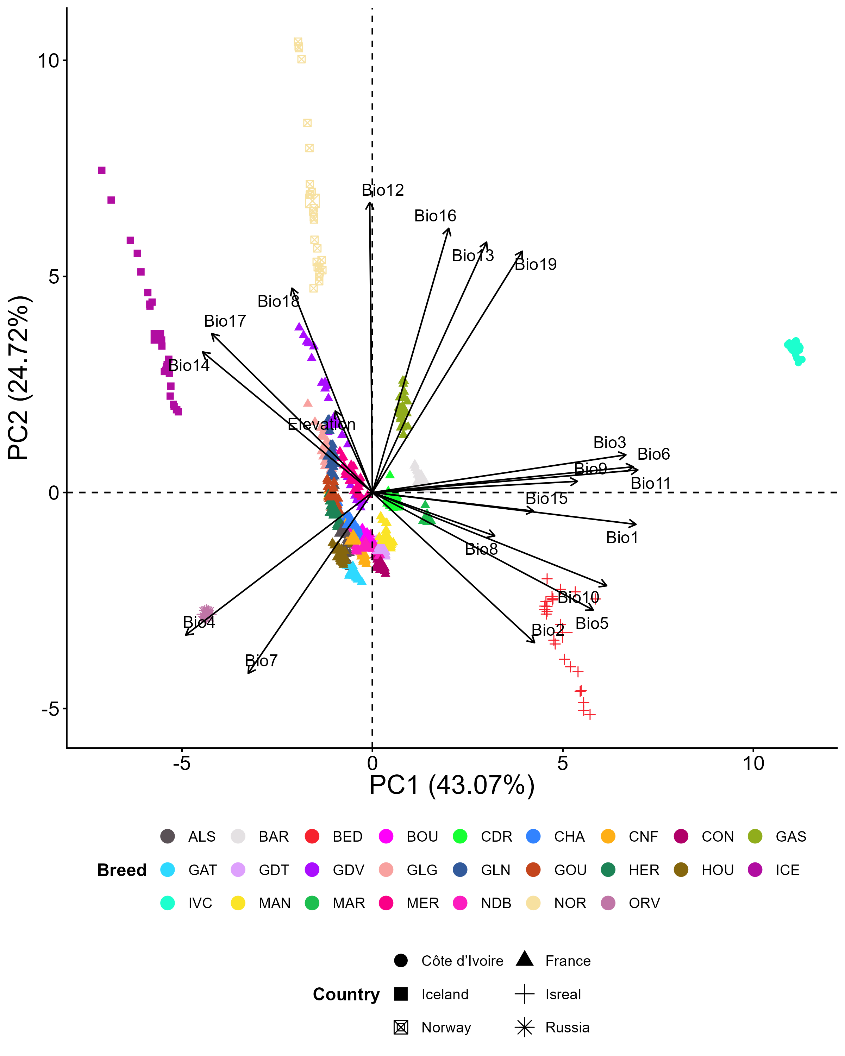
Figure 1 and 2: Distribution of breeds across the first four axes of the climate PCA.

**Figure 3: Cross-entropy curve against the number of ancestral populations based on sNMF ancestry coefficient calculations.**

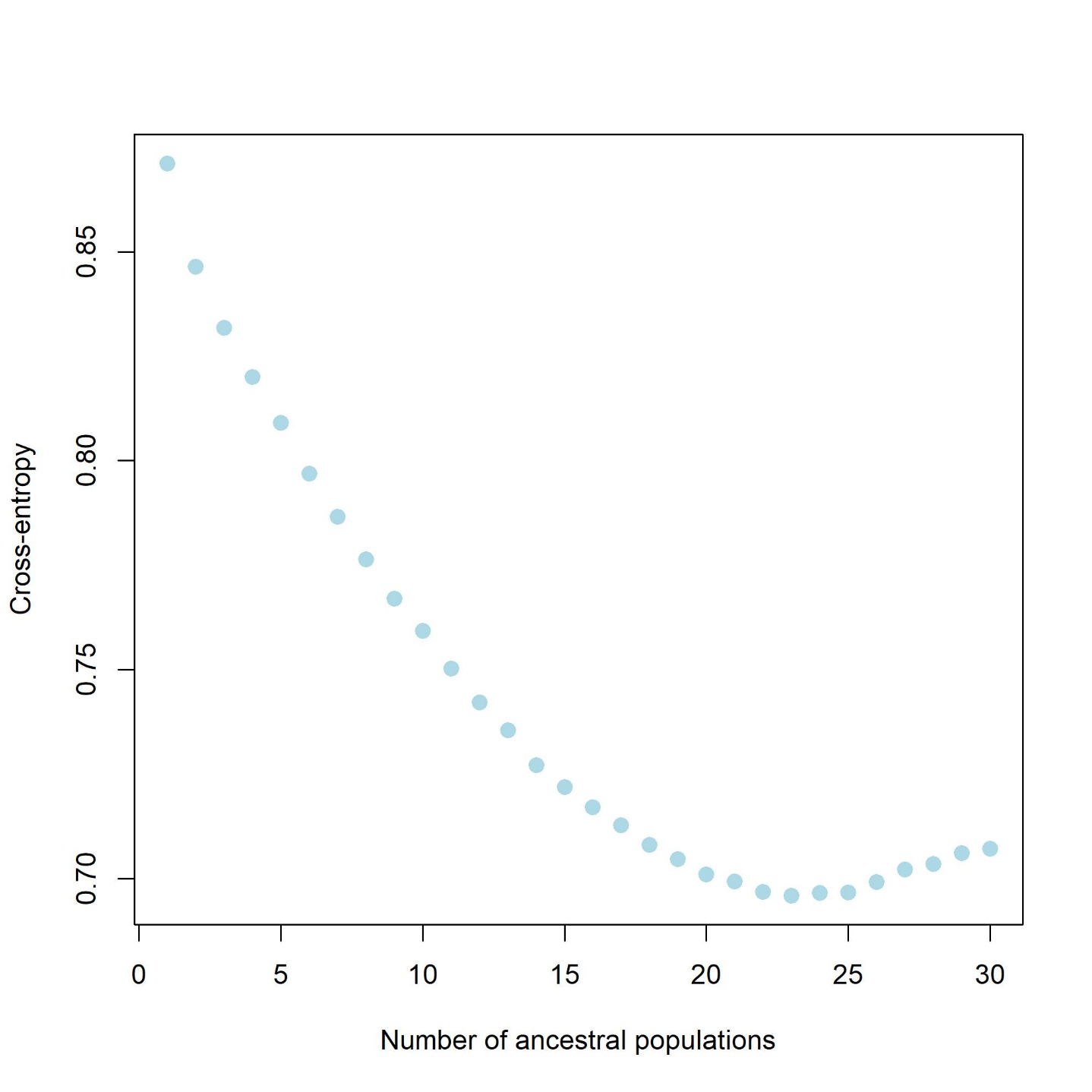

**Figures 4 – 14: Distribution of individuals across latent factor 1 vs Latent Factor `K`. The latent factors are extracted from an LFMM model calculated at K = 25.**

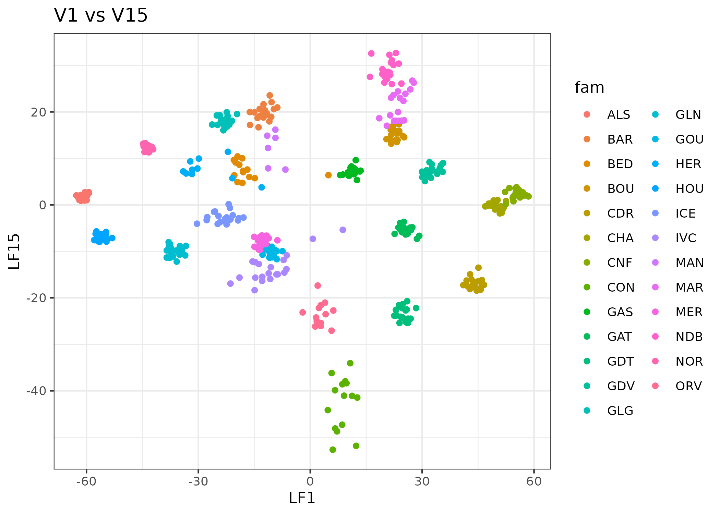

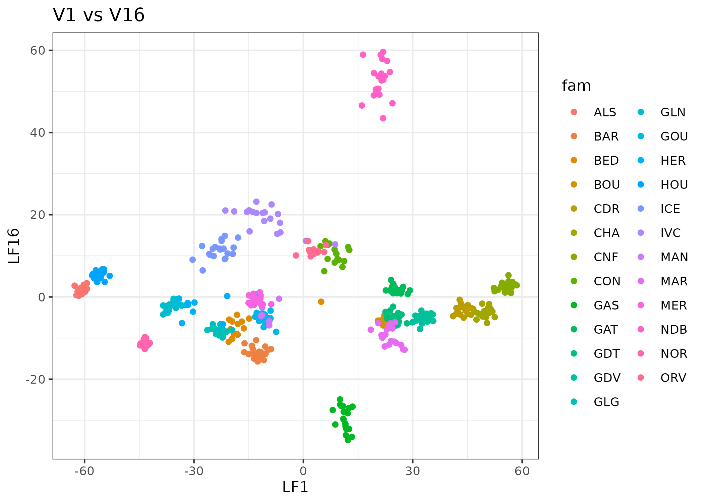

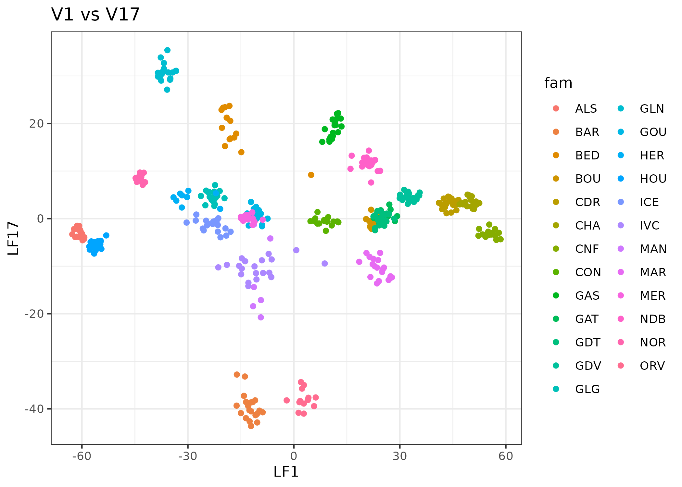

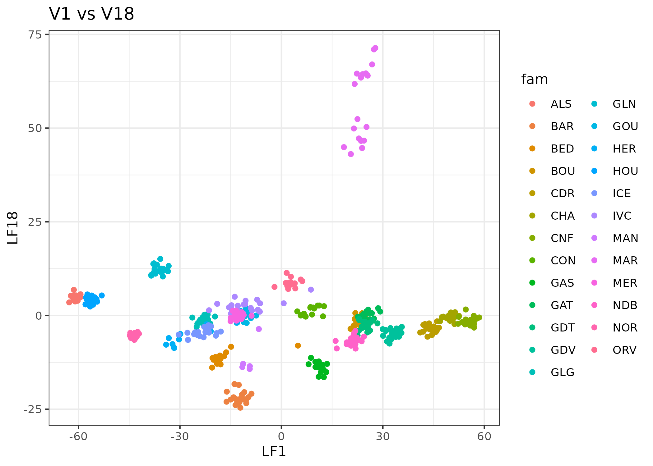

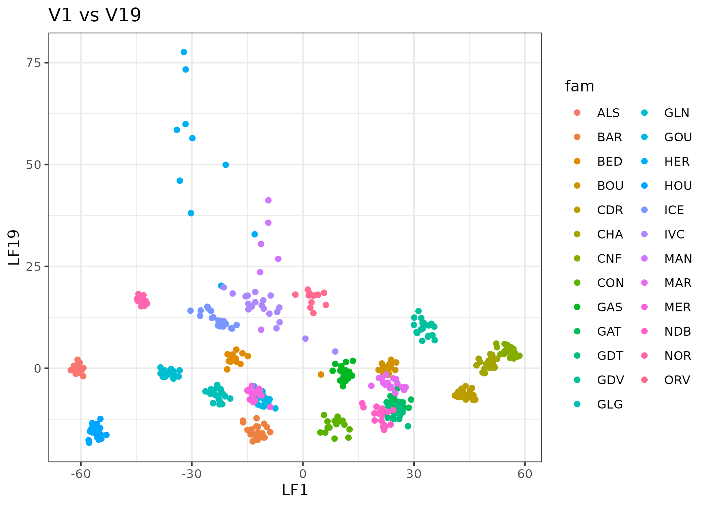

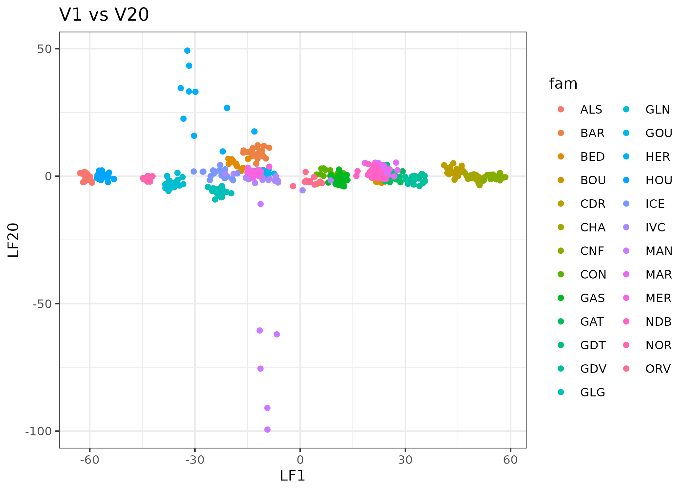

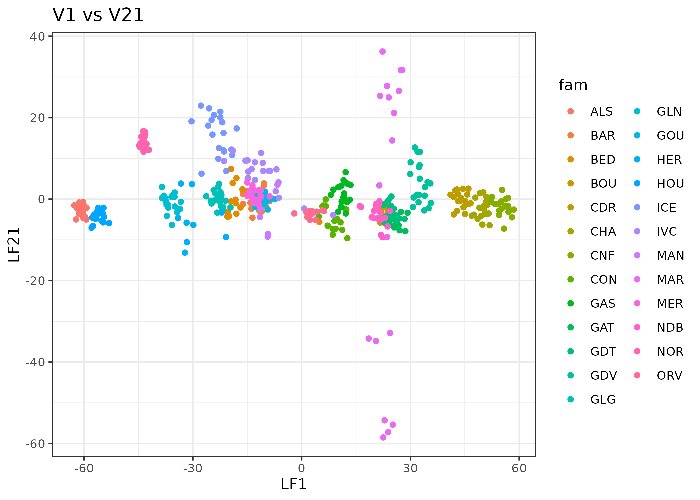

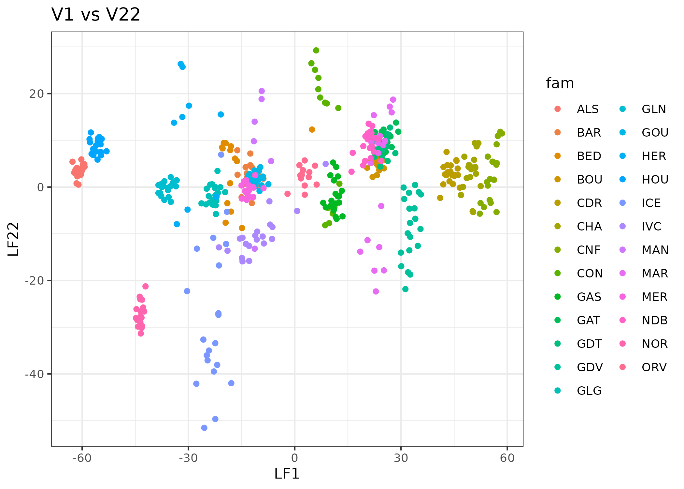

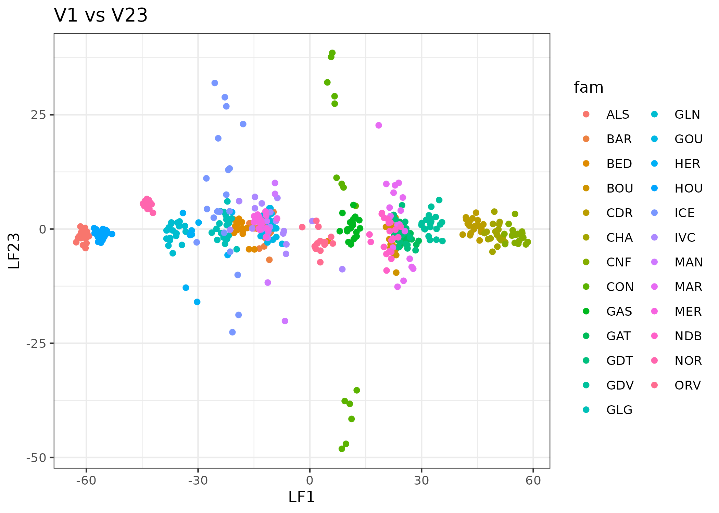

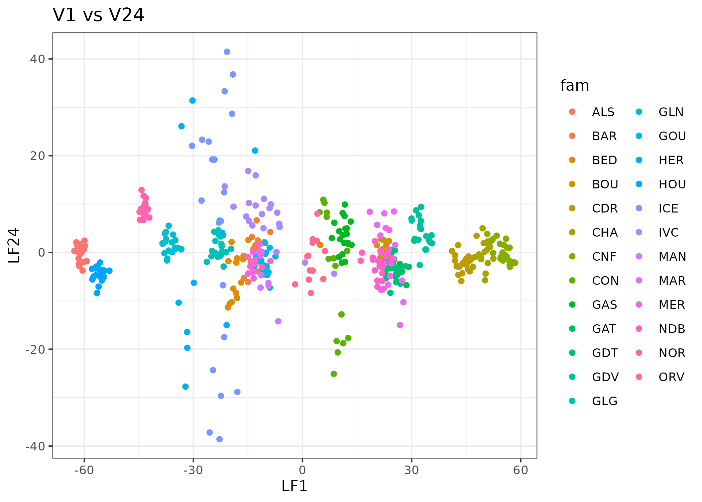

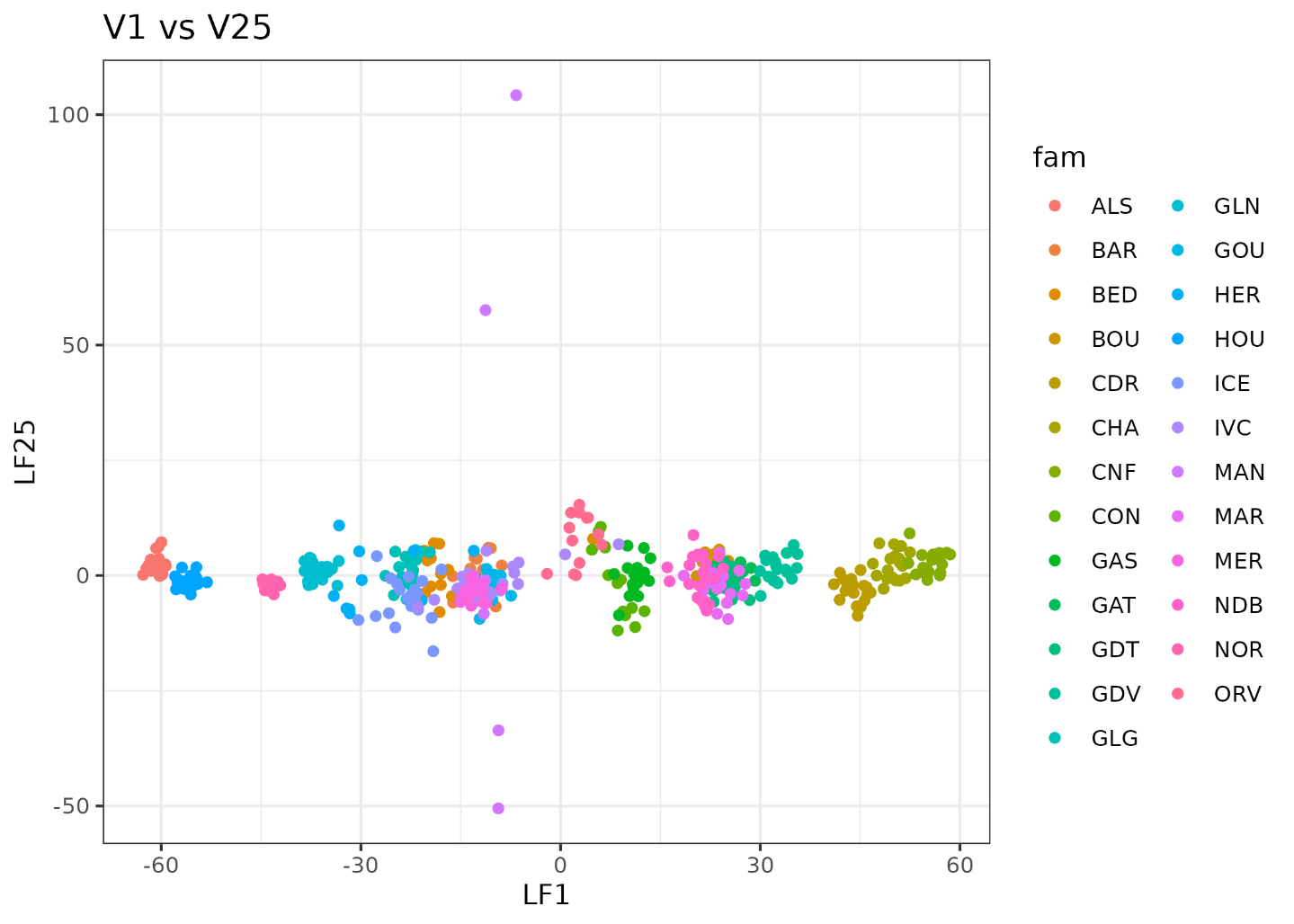
